# Comparison of physics-based and machine-learned predictors for conformational biasing mutations in MAD2

**DOI:** 10.64898/2026.12.11.773289

**Authors:** Lisa Schmidt, Marija Dukic, Sonja Schneider, Alex Faesen, Bert L. de Groot

## Abstract

Metamorphic proteins such as MAD2 can reversibly switch between two structurally and functionally distinct conformers. This unusual protein behavior is the basis for creating regulated master switches in a variety of biological pathways. Single point mutations can shift the equilibrium between conformers and even result in the loss of this metamorphic behavior. Predicting such mutations would allow to study and control protein metamorphosis and thus cellular fates, but it remains challenging. Here, we use alchemical free energy calculations to compute the effect of mutations on the conformational equilibrium of MAD2. An alanine scan of 190 positions identified 25 mutants with state-shifting effects of at least 10 kJ/mol, with 19 favouring the ‘open’ and 6 the ‘closed’ fold. Of the six mutants tested experimentally, five shifted the equilibrium in the predicted direction, while all remained metamorphic. Machine-learning predictors (ProteinMPNN, Frame2seq, ESM-IF1, ThermoMPNN and their ensemble) reproduced the direction of the computed effects only modestly (58–65 % sign agreement, Spearman ρ up to 0.38), and ThermoMPNN performed no better than chance. Charge and helix-propensity terms correlate with the free-energy results but not with the ML scores, which is consistent with electrostatic and secondary-structure effects being resolved by explicit-solvent simulations but not by inverse-folding scores. Large effects arise where side chains sit in rigid, densely packed environments of one state. Residue-interaction networks differ between the states, but we find no clear evidence for an allosteric role of the hub residues beyond local packing.

**Impact:** Metamorphic proteins can switch between distinct structural states to regulate biological functions, but predicting mutations that control these transitions remains challenging. Using MAD2 as a model, we show that physics-based free-energy calculations can identify mutations that bias conformational equilibria and compare them to current machine-learning predictors. This work provides a framework for understanding and engineering conformational switches, with implications for protein design and the study of multistate proteins.

## 1 Introduction

Proteins are characterized by their sequence, structure and dynamics, which enable them to fulfill many different functions. It has been hypothesized that up to 4% of proteins deposited in the Protein Data Bank (PDB), might have a second structurally distinct but stable state, the so-called metamorphic proteins or protein switches.^1^ Since the different folds expose different residues to potential binding partners, these types of protein switches are often found at regulatory checkpoints of biochemical processes^2^. Due to the different downstream interactions, or lack thereof, these proteins are ideally placed to control downstream cascades. Their regulated and reversible fold-switching therefore forms the basis of a biochemical ‘on-off’ master switch.^1–4^

The role of the metamorphic behavior of MAD2 in regulating progression through mitosis is well-characterized. Its metamorphosis is essential for the Spindle Assembly Checkpoint (SAC), which monitors for proper biorientation of the sister chromatids before permitting progression through cell division^5,6^. Mutations that impair MAD2 conformational switching compromise SAC signaling^7^. Disruption of MAD2 function also promotes chromosome instability, with extensive chromosome gains and losses observed following combined loss of MAD2 and p53^8^. MAD2 functions by switching between an ‘open’ and a ‘closed’ conformation.^4,9^ The ‘open’ conformer represents the inactive physiological starting state, while the ‘closed’ conformer can bind the SAC protein CDC20 and therefore represents the active state where SAC signaling is active and mitosis is halted. The thermodynamic preference for isolated MAD2 is the ‘closed’ conformer, even without a bound ligand^5^. While spontaneous MAD2 conversion is rate-limiting due to a substantial kinetic barrier, specialized machinery can accelerate the metamorphosis on demand^10,11^. For example, the AAA^+^-ATPase TRIP13 converts MAD2 from the ‘closed’ to the ‘open’ conformer in an ATP dependent manner, which releases CDC20 and allows mitosis to continue^12,13^. The cellular conformer equilibrium is maintained by TRIP13 which replenishes and favors the ‘open’ MAD2 pool^12^. Thus, cellular conformer populations need not reflect the equilibrium of isolated MAD2.

In general, the equilibrium between metamorphic conformers can be biased by interacting with different ligands such as small molecules or proteins^14,15^. Moreover, it has been shown that single point mutations can influence the conformer equilibrium, or even prevent metamorphosis.^16–18^ However, predicting those sites for mutations with high confidence in the age of large scale machine learning models remains a challenging task.^16^ Here, we present a physics-based workflow to identify single point mutants that shift the equilibrium of the protein fold switch MAD2 based on alchemical free energy calculations^19,20^. Free energy calculations have been applied for protein and ligand design as well as evaluation of multi-state proteins^17,18,21–23,29,30^. Using *in vitro* experiments, we confirmed that 5 out of 6 mutations correctly show the predicted change in conformer equilibrium while retaining their metamorphic ability.

Furthermore, we compare our physics based method^18–20^ with machine learning based predictors (ProteinMPNN,^24^ ESM-IF,^25,26^ Frame2Seq^27^ and ThermoMPNN,^28^ as well as an ensemble of the 4^16^) and are able to show that while overall trends are preserved in some cases, there are some differences that arise from explicit-solvent and dynamics effects of the MD simulations and are not captured in the inverse folding models. Because this comparison uses the MD calculations as the reference rather than a large independent experimental full mutation free energy scan, it should be interpreted as a comparison of prediction behavior within the present computational framework, not as a direct test of accuracy against experiment. Finally, we include suggestions on how to find hotspots that might shift the equilibrium without running a free energy scan of the whole protein.

## 2 Finding point mutants that shift the conformational equilibrium

Alchemical free energy calculations are well established for predicting the effect of mutations on protein stability and on binding to different partners.^17,18,29,30^ For a metamorphic protein such as MAD2, the same approach yields the effect of a mutation on the equilibrium between the two conformers directly: we compute the free energy of transforming the wild-type residue into the mutant residue in each state and take the difference between the states, 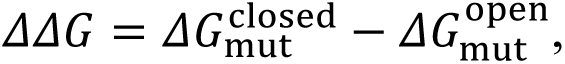 so that positive values indicate stabilization of the open conformer and negative values stabilization of the closed state. All calculations were performed with non-equilibrium free energy calculations using pmx.^18–20^

We ran an alanine scan over the whole protein (190 mutants) to identify residues whose mutation clearly shifts the equilibrium between the two states. We considered a mutation to shift the equilibrium if |*ΔΔG*| ≥ 10 kJ/mol, which corresponds to an approximately ≈48-fold change of the equilibrium constant at 310.15 K and should be large enough to be resolved experimentally. Twenty-five mutants satisfied both criteria (*p* < 0.05 for all, *p* < 0.01 for 19). Of these, 19 stabilized the open state and only 6 the closed state (Fig S1).

When comparing our predictions to the literature, we found that the direction of our prediction agrees with the published one (Table S1) for six out of nine point mutations with a reported equilibrium-shifting effect. For the mutation at W75 and L153 we predict no strong shifting effect (*ΔΔG* = 1.4 ± 2.6 kJ/mol and *ΔΔG* = −1.1 ± 3.3 kJ/mol), while Yang and coworkers reported a shift towards the closed state.^31^ However, the corresponding study introduced a double mutation, whose effect may differ from that of the single point mutation^31^ (see non-additivity^29,32^). For H191 we obtain *ΔΔG* = −9.7 ± 11.3 kJ/mol, which nominally favors the closed state, whereas the literature reports stabilization of the open state.^31^ The statistical uncertainty exceeds the value itself, so this calculation is consistent with no shift and does not by itself contradict the published result; additional sampling would be required to resolve this case.

To further check the validity of the predictions, we purified six MAD2 mutants (L13A, V68A, V131A, T187A, T188A, V193A), three predicted to stabilize the open (T187A*, T188A, V193A) and three the closed state (L13A, V68A, V131A*; for each state 2 with |*ΔΔG*|>10 kJ/mol and * with |*ΔΔG*|<=10 kJ/mol; Fig 1A, C), as well as the wild-type and previously described ‘loopless’ (LL) mutant, that largely traps MAD2 in the ‘open’ conformer^4^. Open and closed MAD2 form an asymmetric conformational dimer with a reported dissociation constant of approximately 1.5 µM^10,33^. We observed that MAD2^WT^, as well as the L13A, V68A, V131A and, to a lesser extent T187A, elute as a dimer after size exclusion chromatography (SEC; performed at >10 μM concentrations) (Fig S2). In contrast, MAD2^LL^ cannot dimerize because of its inability to convert to the ‘closed’ conformer. The same is true for MAD2 T188A and V193A, suggesting that they too might struggle to convert. When tested at lower concentration (30 nM) using Mass Photometry, we observed largely monomers with small dimer populations for MAD2^WT^ and V131A, showing that these dimers are not constitutive (Fig S3).

**Figure 1:**
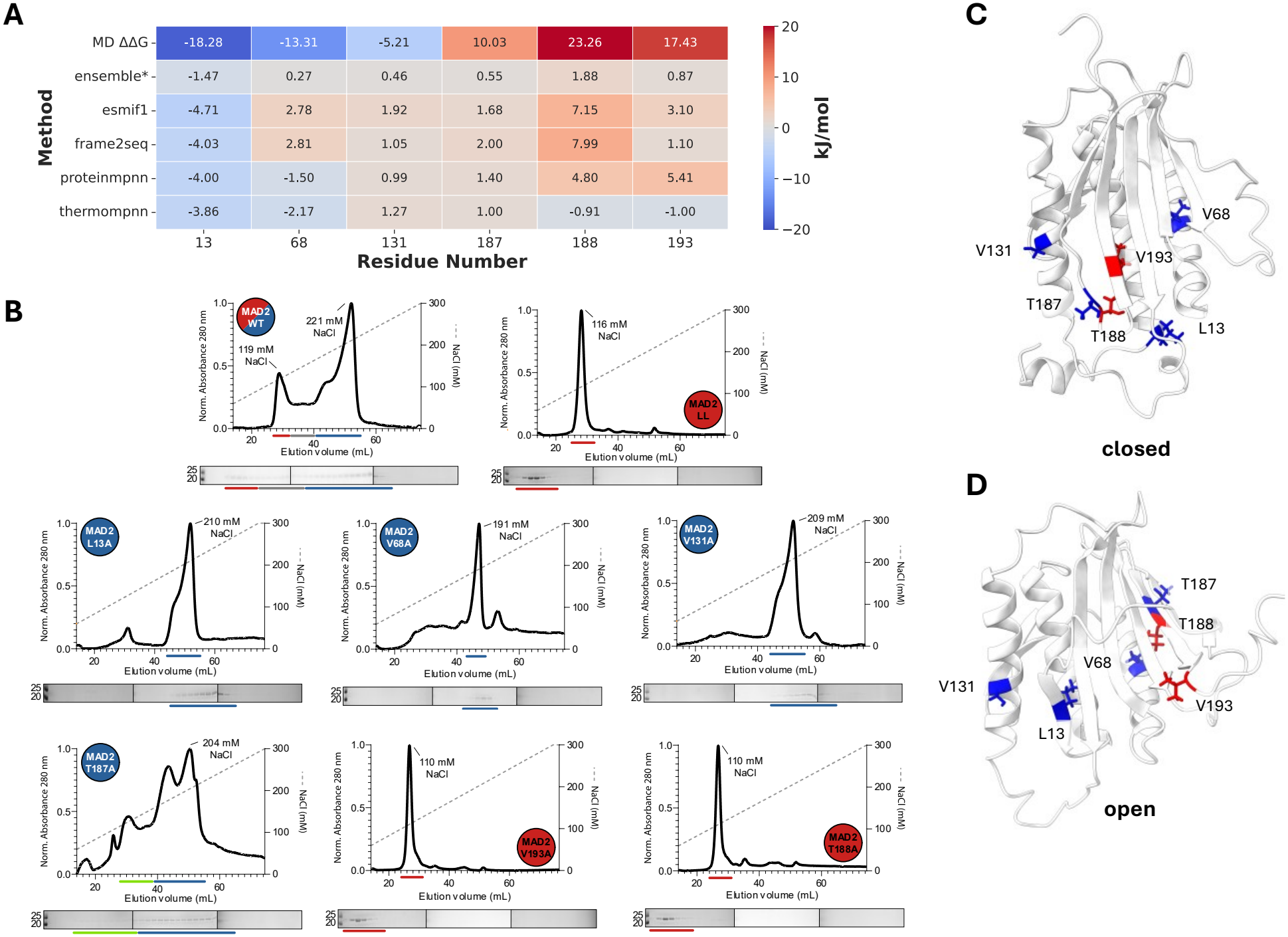
Predicted and measured state bias of six alanine mutants. **(A)** Predicted shift of the open–closed equilibrium for L13A, V68A, V131A, T187A, T188A and V193A: MD ΔΔG (top row) and ML scores. Positive values (red) favour the open state, negative values (blue) the closed state. Units are kJ/mol (MD: −18.3, −13.3, −5.2, +10.0, +23.3, +17.4); the ensemble score is unitless (*). **(B)** Ion-exchange chromatograms testing for conformer identity of the MAD2 variants. SDS-PAGE of the fractions are shown below chromatograms. Wild type elutes as an open peak (119 mM NaCl, red bar) and a closed peak (221 mM, blue bar). L13A (210 mM), V68A (191 mM) and V131A (209 mM) elute as closed; T188A and V193A (110 mM) elute as open. T187A gives several peaks (204 mM and others). MAD2LL (116 mM) is the positive control for a ‘open’ conformer. Shown on the left y-axis is absorbance at 280 nm normalized to highest value, while the dashed line is the NaCl gradient (right y-axis). **(C,D)** Mutated residues (sticks; red = predicted open, blue = predicted closed) on the closed (C)) and open (D) structures.

Because of their distinct 3D-folds and exposed surface residues, the ‘open’ and ‘closed’ MAD2 conformers can be separated by their different surface electrostatic potentials^5^. Therefore, we used ion-exchange chromatography to identify the conformer distribution of our purified MAD2 variants (Fig 1B). As expected, the wild-type showed a mixture of conformers with a preference of the ‘closed’ conformer (eluting typically at ~220 mM NaCl) over the ‘open’ conformer (eluting typically at ~120 mM NaCl). In contrast, the relatively conformer-stable MAD2^LL^ showed only the ‘open’ conformer. Next, we screened the various predicted mutants and we noted that the majority (L13A, V68A, V131A, T188A and V193A) largely adopted only one fold. These experiments showed that mutants L13A (‘closed’), V68A (‘closed’), V131A (‘closed’), T188A (‘open’) and V193A (‘open’) adopted mainly the predicted conformers (Fig 1B).

The closed-state mutant V131A had a comparatively small predicted shift (−5 kJ/mol) but nevertheless showed a clear experimental trend towards the closed state. Mutant T187A (predicted *ΔΔG* ≈ 10 kJ/mol) seemed structurally ambiguous, albeit with a preference for the ‘closed’ conformer, where an ‘open’ conformer was predicted. Together, these observations suggest that larger shifts may be required to stabilize the ‘open’ than the ‘closed’ conformer, which matches the literature on MAD2 that indicates that the ‘closed’ conformer is intrinsically favored in the wild type.^4,9,31,34^ The striking difference between the neighboring residues T187 and T188 is likely due to opposing positions on the structurally mobile beta strand in the (Fig 1C).

In contrast to the wild-type protein, the MAD2 variants mainly prefer a single fold (Fig 1B). Therefore, we wondered if these mutants can still convert between conformers. We tested this with two complementary assays. First, we tested if the MAD2 variants are still able to bind CDC20, which is only possible when MAD2 is in the ‘closed’ conformer. We incubated all MAD2 variants with a GST-tagged CDC20 peptide that contains the MAD2 interaction motif (MIM) (Fig 2, Fig 3 Step 1). We incubated them for either 1 hour or two days, to ensure enough time for the ‘open’ MAD2 conformers to convert while still observing changes in conversion kinetics. This showed that all MAD2 variants can interact with CDC20 after two days, establishing that the mutants that defaulted to the ‘open’ conformer can convert to the ‘closed’ conformer. We observed however that the already slow kinetics of MAD2-CDC20 complex formation are even further slowed down, as the homogenous ‘open’ MAD2 mutants did not show any complex formation after 1 hour. Conversely, the MAD2 variants that are more stable in the ‘closed’ conformer, formed the complex with similar or even increased efficiency compared to MAD2^WT^. While this would require further testing, this is consistent with a model where the conformer equilibrium is shifted in the direction of the ‘open’ or ‘closed’ conformers. The shift potentially leads to an increase in the transition barrier to convert to the ‘closed’ conformer for the ‘open’ stabilized conformers. Even though ‘closed’ stabilized conformers interact with CDC20 at similar time-scales as the wild type, this interaction is still much slower than typical protein-protein interactions due to the requirement of CDC20 to thread through the seatbelt region of MAD2^35,36^.

**Figure 2:**
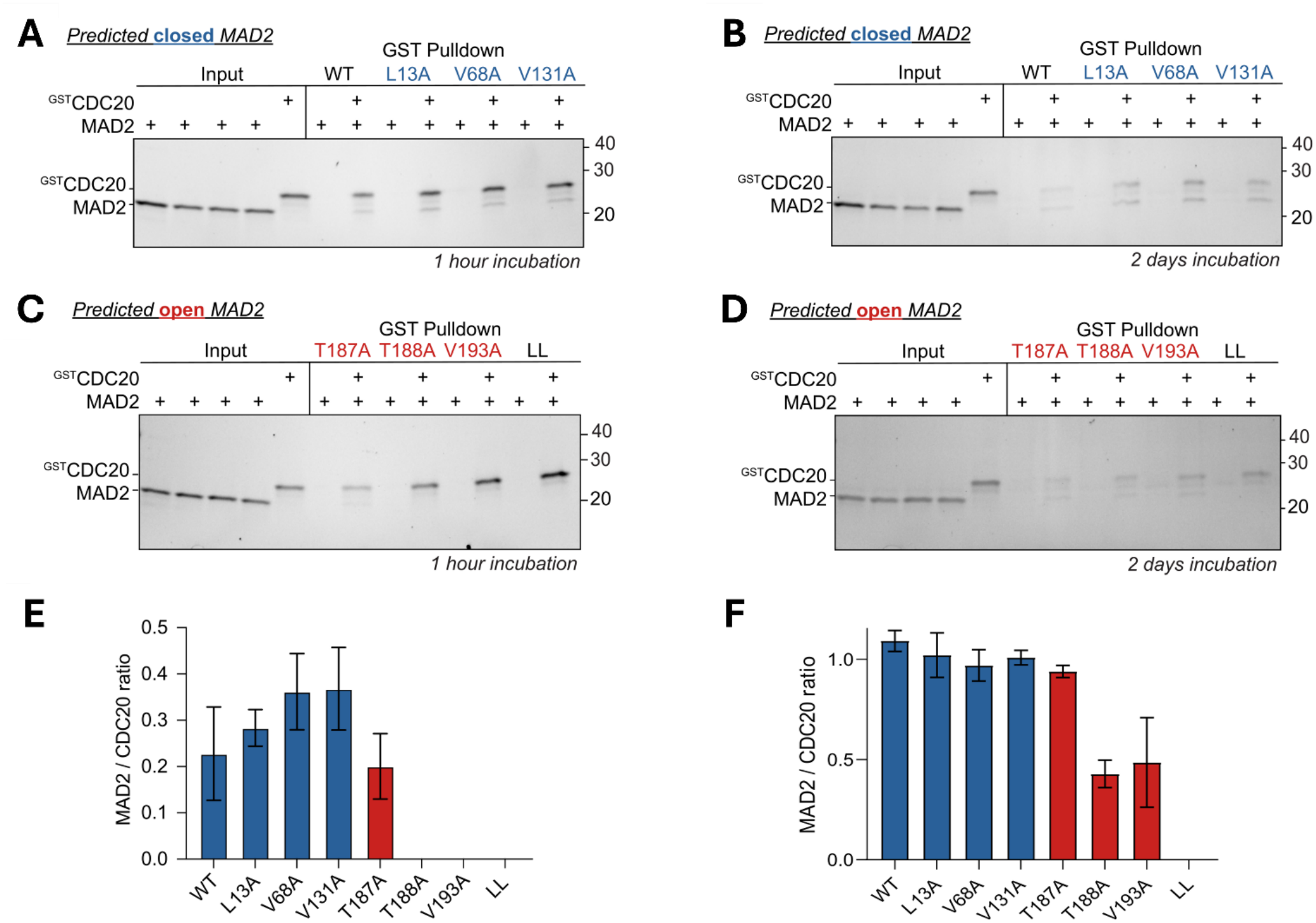
Assembly of ‘closed’ MAD2-CDC20 complex. (A-D) MAD2 can only interact with CDC20 in the ‘closed’ conformer. All MAD2 variants were able to interact with CDC20 after two days, showing that all MAD2 variants are functional and that the ‘open’ MAD2 variants are able to convert. CDC20 is used as bait. Blue and red denote MAD2 variants predicted to default to the ‘closed’ or ‘open’ conformer, respectively. **(E-F)** Quantification of MAD2:CDC20 ratio after one hour (n=3). The predicted ‘closed’ mutants form the complex with similar or increased efficiency compared to MAD2WT. The predicted ‘open’ mutants and MAD2LL do not form the complex after one hour with the exception of T187A.

**Figure 3:**
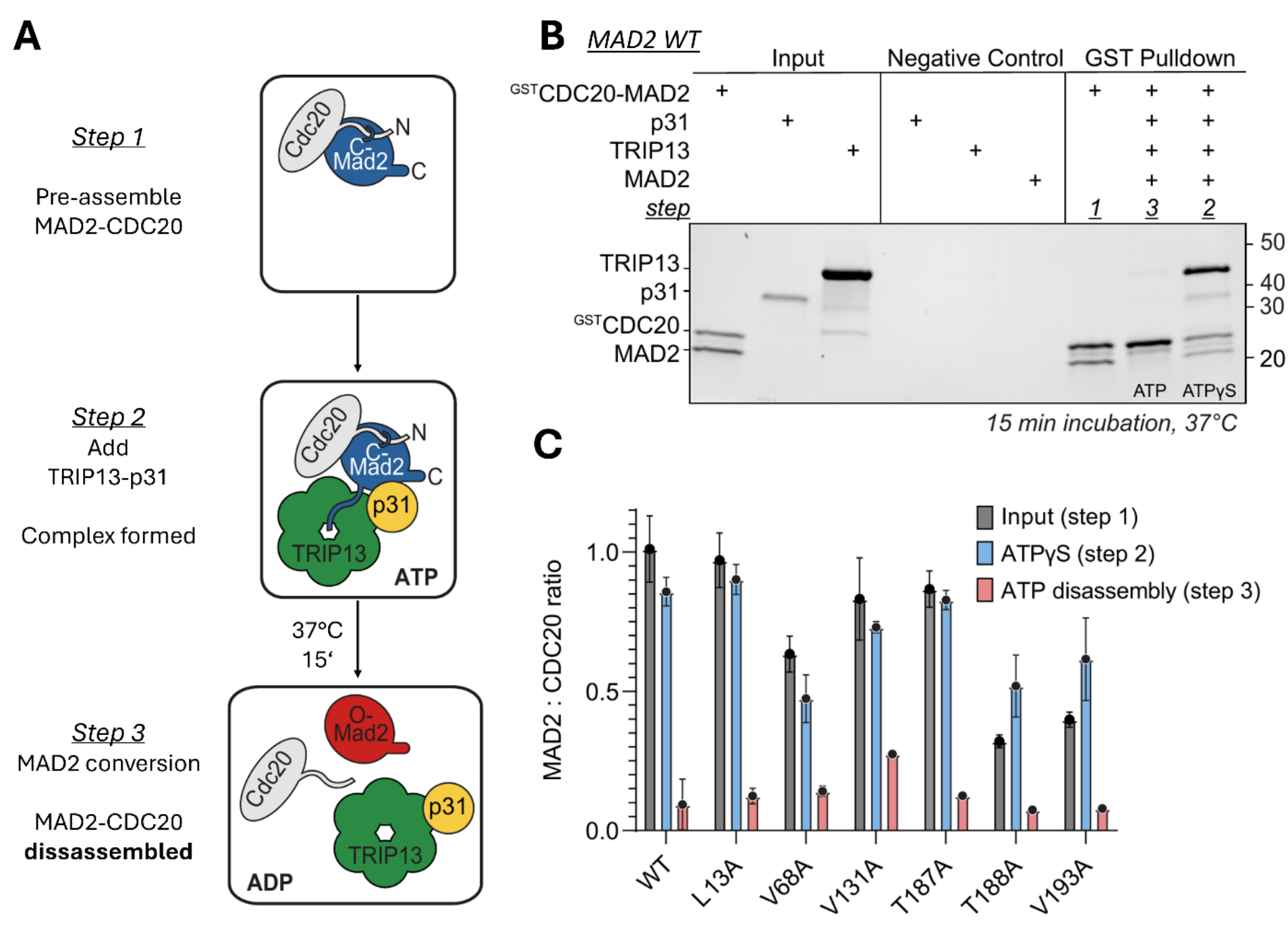
MAD2 remodeling by TRIP13. A: TRIP13 AAA^+^-ATPase with its cofactor p31 **^comet^** disassembles the MAD2-CDC20 complex by converting MAD2 from the ‘closed’ to ‘open’ conformer. **B:** Stainfree SDS-PAGE gel of in vitro GST-Pulldown experiment showing TRIP13 remodeling of MAD2. The preformed ^GST^CDC20-MAD2 complex (Step 1, panel A) is disassembled by TRIP13/p31 **^comet^** in an ATP dependent manner (Step 3, panel A). ATPγS stabilizes the transient ^GST^CDC20-MAD2-TRIP13-p31 **^comet^** complex for visualization (Step 2, panel A). All proteins were incubated at 37°C for 15 minutes. **C:** Quantification of MAD2:CDC20 ratio of the preformed complex (Step 1 (panel A), grey), after treatment with TRIP13/p31 **^comet^** with either ATPγS (Step 2 (panel A), blue) or ATP (Step 3 (panel A), red) (n=3).

This establishes that all tested MAD2 variants other than MAD2^LL^, can adopt or convert to the ‘closed’ conformer. Next, we used a second assay to test if they can also be converted to the ‘open’ conformer. We incubated the assembled MAD2-CDC20^MIM^ complexes with the AAA^+^-ATPase TRIP13 and its co-factor p31**^comet^** to convert ‘closed’ MAD2 to the ‘open’ conformer in an ATP dependent manner. A conversion results in the release of the CDC20 peptide by MAD2, which can be monitored using a similar pull-down experiment (Fig 3 Step 3, Fig S4). The addition of ATPγS instead of ATP stabilizes the transient interaction of the TRIP13 hexamer to the MAD2-CDC20 complex (Fig 3 Step 2). Using this assay, we observed that all MAD2 variants can be remodeled by TRIP13/p31**^comet^**. Overall, this showed that, although the relative stability and thus conformer equilibria have shifted largely in the predicted direction, all designed MAD2 mutants are still metamorphic and none of the mutants forced MAD2 into a locked conformer.

## 3 Comparison with ML-based predictors

Machine-learning-based predictors are increasingly used to design protein switches and to identify point mutations that shift the equilibrium towards one state.^16^ Because they are faster than MD based methods such predictors can give a quick overview, however, their quantitative accuracy is limited.^16^

We compared our free energy results with five predictors that are widely used in protein design (ProteinMPNN,^24^ Frame2seq,^27^ ESM-IF1,^25,26^ ThermoMPNN^28^ and ensemble of these^16^) using the conformational biasing framework as described by Cavanagh and coworkers.^16^ For each mutant, the predicted bias towards the open state was obtained from the scores computed on the two state structures, such that positive values indicate stabilization of the open state. Across the 190 alanine mutants, the correlation with the MD *ΔΔG* was weak to moderate for all predictors except ThermoMPNN (Table 1): Spearman *ρ* ranged from 0.25 (Frame2seq) to 0.38 (ensemble), whereas ThermoMPNN showed no relation (*ρ* = 0.04). Linear fits explained at most 14 % of the variance (*R*^2^ ≤ 0.14), and the residual error (RMSE ≈ 1.7 kcal/mol) was close to the standard deviation of the MD *ΔΔG* itself (1.8 kcal/mol), i.e. the predictors capture only a small part of the variation in the MD results (Fig 4A).

**Figure 4:**
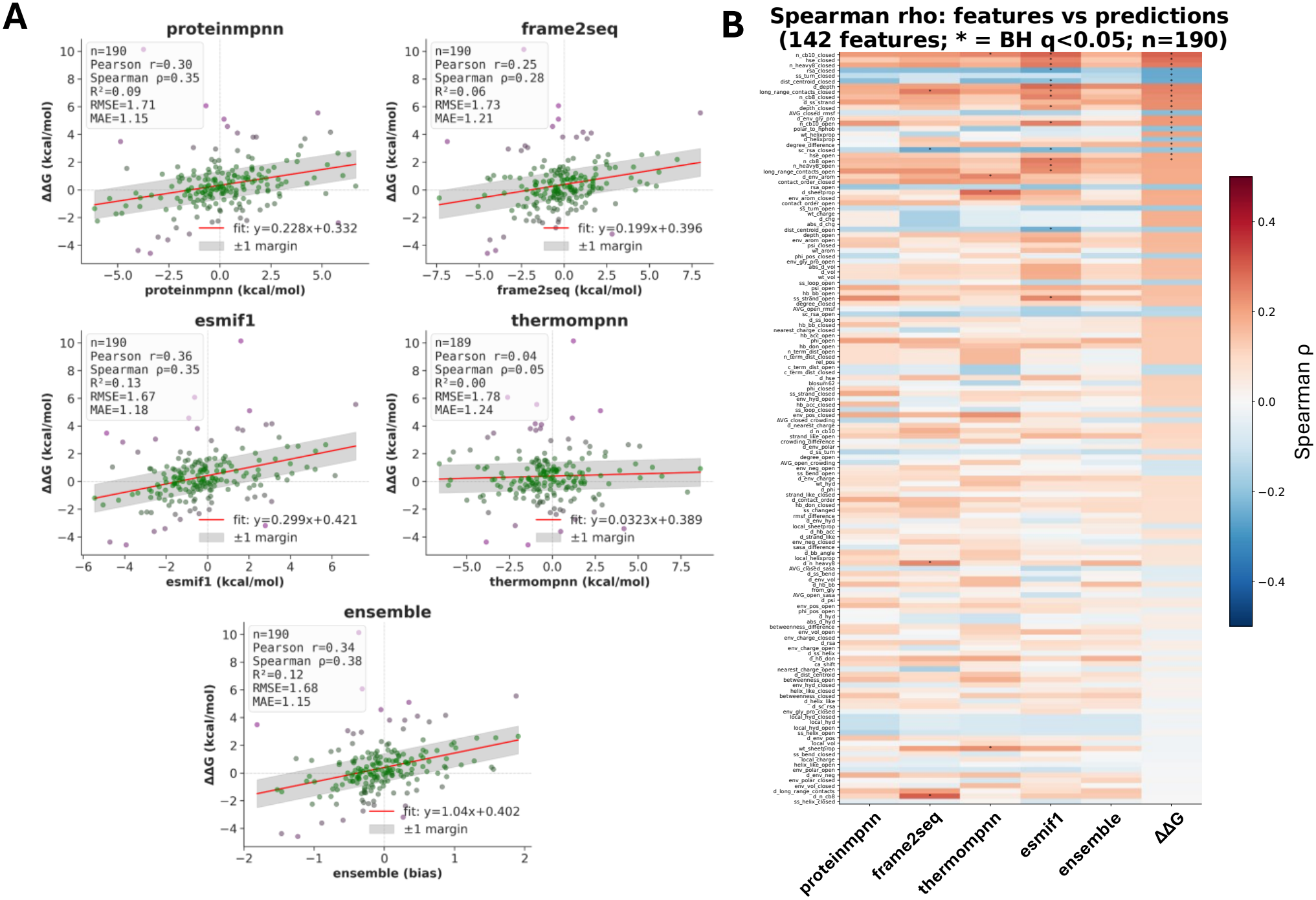
ML predictions versus MD, and descriptor correlations. **(A)** ML-predicted bias versus MD ΔΔG for the alanine scan (n = 190). Red line: least-squares fit; grey band: 1 kcal/mol margin. Insets give Pearson r, Spearman ρ, R², RMSE and MAE (Table 1). **(B)** Spearman ρ between 142 descriptors (rows) and MD ΔΔG or ML scores (columns), sorted by |ρ(ΔΔG)|. * Benjamini-Hochberg corrected q < 0.05. Colour scale: ρ from −0.5 to 0.5.

**Table 1:** Agreement of ML predictions with MD ΔΔG for the 190 alanine mutants.

| Predictor | Pearson *r* | Spearman *ρ* | *R*<sup>2</sup> | RMSE (kcal/mol) | MAE (kcal/mol) | Sign agreement (%) |
|---|---|---|---|---|---|---|
| ProteinMPNN | 0.297 | 0.354 | 0.088 | 1.71 | 1.15 | 62.1 |
| Frame2seq | 0.239 | 0.254 | 0.057 | 1.74 | 1.21 | 60.5 |
| ESM-IF1 | 0.367 | 0.348 | 0.135 | 1.66 | 1.17 | 58.4 |
| ThermoMPNN | 0.032 | 0.042 | 0.001 | 1.78 | 1.24 | 47.9 |
| Ensemble | 0.342 | 0.377 | 0.117 | 1.68 | 1.15 | 65.3 |

The direction of the predicted shift agreed with the MD result in 65.3 % of the alanine mutants for the ensemble (*p* < 0.001, binomial test against 50 %), 62.1 % for ProteinMPNN (*p* = 0.001), 60.5 % for Frame2seq (*p* = 0.005), and 58.4 % for ESM-IF1 (*p* = 0.02). ThermoMPNN (47.9 %, *p* = 0.6) did not perform better than chance. Restricted to the 25 mutants with |*ΔΔG*| ≥ 10 kJ/mol, ProteinMPNN (80 %, 20/25, *p* = 0.004) and ESM-IF1 (72 %, 18/25, *p* = 0.04) agreed best, whereas the ensemble (68 %), Frame2seq (56 %) and ThermoMPNN (48 %) were not significantly better than chance. Thus, the predictors reproduce the overall direction of the effects only modestly (Fig 4A).

We next compared the ML predictors for the six mutants that we tested experimentally (Fig 1). All predictors correctly predicted the closed state for L13A. For V131A, all ML predictors predicted the open state, whereas the experiments and MD indicated the closed state. For T188A and V193A, all predictors except ThermoMPNN predicted the open state, in agreement with the experiments. For V68A, only ProteinMPNN and ThermoMPNN predicted the experimentally observed closed state, whereas the other models predicted the open state. For T187A all predictors predicted the open state, while the experiment showed no clear trend. In total, the predictors were correct for 4 (ProteinMPNN), 3 (Frame2seq, ESM-IF1, ensemble) and 2 (ThermoMPNN) of the six mutants.

## 4 Protein dynamics and residue connectivity

In addition to the free energy calculations, we ran MD simulations of both wild-type states (three replicas, 15 µs in total per state) to compare residue fluctuations, residue-residue interactions and correlated motions between the open and the closed state. As expected on this timescale, no transitions between the states were observed, but we detected state-specific differences in residue interactions (a DSSP comparison Fig 5A-B) and mutation biases grouped after secondary structure rearrangement can be found in Fig S5).

**Figure 5:**
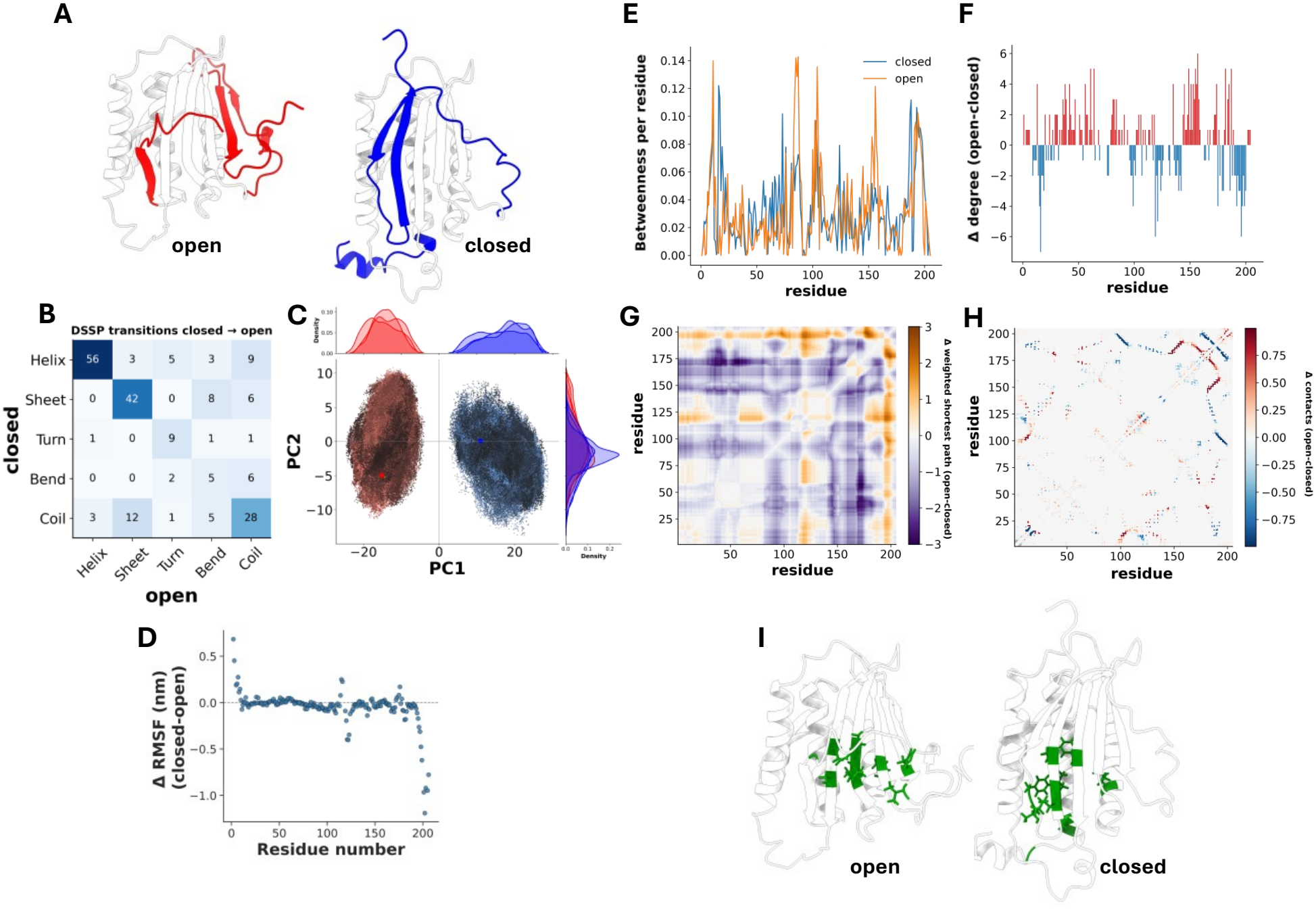
Dynamics and residue networks of the open and closed state. **(A)** Open (left) and closed (right) MAD2; main rearranging segments in red (open) and blue (closed). **(B)** DSSP class of all 206 residues, closed (rows) → open (columns), as residue counts; 140 (68%) keep their class. **(C)** Joint PCA of both states (open red, closed blue; dots = means; marginal densities per replica); PC1 explains ∼82% of the variance and PC2 ∼3%. **(D)** RMSF difference (closed − open, nm); negative values mark higher flexibility in the open state, strongest at the C-terminus. **(E-H)** Residue interaction networks (contact occupancy > 75%, correlated motion). (E) Betweenness per residue, closed (blue) and open (orange). (F) Change in degree (open − closed; red = gain in open). (G) Change in weighted shortest path (open − closed). (H) Change in contacts (open − closed). **(I)** The ten residues with highest betweenness per state (green) on the open and closed structures.

The root-mean-square fluctuation (RMSF) per residue was higher for more solvent-exposed residues (Spearman *ρ* = 0.55 for the closed and 0.50 for the open state between RMSF and solvent accessible surface area). Differences in RMSF between the two states were small and located mainly at the N- and C-terminal ends (Fig 5D).

We constructed a residue interaction network for each state, in which residues are nodes and two residues are connected if they are in persistent contact (occupancy >75 % of trajectory length) and move in a correlated fashion. Both networks consist of a single connected component of 206 residues. The open state has slightly more edges than the closed state (728 vs. 706; mean degree 7.10 vs. 6.89), but the per-residue change in degree is not significant (paired Wilcoxon test, *p* = 0.18; 90 residues gain and 67 lose connections). The open-state network is, however, more strongly coupled: the mean edge correlation is higher (0.78 vs. 0.74), the average weighted shortest path is shorter (1.55 vs. 2.00) and the diameter is smaller (14 vs. 16 hops). The networks also differ in their community structure: the closed state splits into 16 communities (4-21 residues each), the open state into 10 communities (9-34 residues), at nearly identical modularity (0.53 in both), i.e. the open state is organized in fewer and larger communities (Fig 5E-H, Table S2).

The residues with the highest betweenness centrality (“hubs”) differ between the states. In the closed state, the ten highest-ranking residues are G10, G15, S16, K73, F102, F186, T187, K192, S195 and V193, they cluster in the N-terminal region and in the C-terminal segment that rearranges between the states. In the open state, they are G10, V83, Q84, K85, L86, Q101, D103, I155, H191 and V193 concentrated around strand 84-87 and the adjacent segment 102-104. Only G10 and V193 are among the ten main hubs of both states. While in the closed state most connectivity-hubs lay on a more vertical interconnection of the rearranging C-term sheet with the non-changing sheet, in the open state we see more of a horizontal connection formed between the 4 non-switching and the switching sheets (Fig 5I). Residues can keep their role as hubs while changing their interaction partners: V193 retains its local contacts to residues 191-195 in both states, but its long-range contacts change from residues 20, 23, 103, 104, 185 and 186 in the closed state to residues 156-159 in the open state. Similarly, G10 loses its contacts to residues around residue 120 in the open state and gains a contact to residue 101.

Locally, the largest gain in connectivity in the open state occurs around residues 150-155 (on average three additional contacts), whereas the C-terminal residues 192-197 lose most connections (on average three fewer). Further, we detected more connections between the beta-hairpin (residues 42-58) in the open than in the closed state.

Finally, we performed a principal component analysis (PCA) of both states to compare the explored conformational space. The two states separate along PC1 (∼82 % of variance, major rearrangements in C-term end). PC2 (∼3% of variance) relates to rearrangements at the N-terminal end (Fig 5C). We saw no significant difference in the amount of explored conformational space.

## 5 Correlations with structure and dynamics derived features

To identify which properties determine how an alanine point mutation shifts the preference of MAD2 between its two conformations, we correlated the MD free-energy results (*ΔΔG*; n = 190) with 142 structural, dynamical and sequence descriptors derived from the equilibrium ensembles of both states and from the wild-type sequence (Spearman *ρ*, Fig 4A, Fig S6). Three groups of features stood out. The strongest association was with the change in side-chain charge on mutation (*ρ* = 0.34; equivalently the wild-type residue charge *ρ* = −0.34, since all substitutions were to alanine) and more weakly, with its magnitude (*ρ* = 0.21), indicating that removal of charged residues is a major determinant of state preference in an alanine scan. Next, were differences between the two states in local dynamics and hydrogen bonding, namely the RMSF difference (*ρ* = −0.29) and the difference in backbone hydrogen bonds (*ρ* = 0.24). Finally, secondary-structure energetics contributed: the product of the change in helix propensity and the local helical content in the closed and open state (*ρ* = −0.27 and −0.31, respectively) and the local *β*-sheet propensity (*ρ* = −0.24). All correlations were moderate (|*ρ*| ≤ 0.34), so no single descriptor explains more than about a tenth of the rank variance, which suggests that biasing is multifactorial.

The ML-based predictors recovered a different, partly overlapping subset (Table 2). For ProteinMPNN, Frame2seq, ESM-IF1 and the ensemble, the highest-ranked descriptors were the state-to-state differences in backbone hydrogen bonding (hydrogen bonds donated and total; *ρ* = 0.22–0.29) and for Frame2seq, ESM-IF1 and the ensemble, in solvent exposure and packing (*Δ*RSA, *Δ* side-chain RSA, *Δ* heavy-atom neighbors and half-sphere exposure; |*ρ*| = 0.20-0.32). The RMSF difference also correlated with ProteinMPNN, ESM-IF1 and ensemble predictions (*ρ* = -0.21 to -0.31), with the same sign and similar magnitude as for the MD free energies. ProteinMPNN additionally correlated with the distance to the chain termini (|*ρ*| = 0.20), indicating a position-along-sequence trend. ThermoMPNN showed no significant correlation with any descriptor (all *p* > 0.05), likely because it was trained to predict stability changes in a single structure rather than state-specific preferences.

**Table 2:** Spearman ρ between selected descriptors and each method. — = not among that method’s listed top descriptors; italic = p > 0.05.

| Descriptor | MD *ΔΔG* | ProteinMPNN | Frame2seq | ThermoMPNN | ESM-IF1 | Ensemble |
|---|---|---|---|---|---|---|
| *Δ* backbone H-bonds (state) | 0.24 | 0.22 | 0.29 | *0.13* | 0.26 | 0.29 |
| *Δ* H-bond donors (state) | — | 0.25 | 0.28 | *0.14* | 0.23 | 0.28 |
| RMSF difference | −0.29 | −0.21 | — | — | −0.31 | −0.29 |
| *Δ* RSA (state) | — | — | −0.26 | — | −0.32 | −0.24 |
| *Δ* side-chain RSA (state) | — | — | −0.27 | — | −0.30 | −0.22 |
| *Δ* heavy-atom neighbours (state) | — | — | 0.20 | — | 0.28 | — |
| *Δ* charge (mutation) | 0.34 | — | — | — | — | — |

Taken together, the predictors register the structural rearrangement between the two states (burial and hydrogen bonding) in the same direction as the MD calculations. In contrast, the charge- and helix-propensity terms that rank highly for the MD free energies are largely absent from the top descriptors of the predictors, the only exception being the difference in negatively charged neighbors for the ensemble (*ρ* = 0.19). This is consistent with electrostatics and secondary-structure energetics being captured by explicit-solvent free-energy calculations but only weakly by inverse-folding scores.

## 6 Structural determinants of large state-dependent mutation effects

We analyzed the alanine scan (190 mutants) and defined hotspots as mutants with |*ΔΔG*| ≥ 10 kJ/mol, where *ΔΔG* is the MD-derived difference between the two states (25 hotspots vs. 165 other positions; Fig 6A,E). Structural and dynamical descriptors of the wild-type residues were compared between the groups with a two-sided Mann-Whitney test and effect sizes are reported as the area under the ROC curve (AUC).

**Figure 6:**
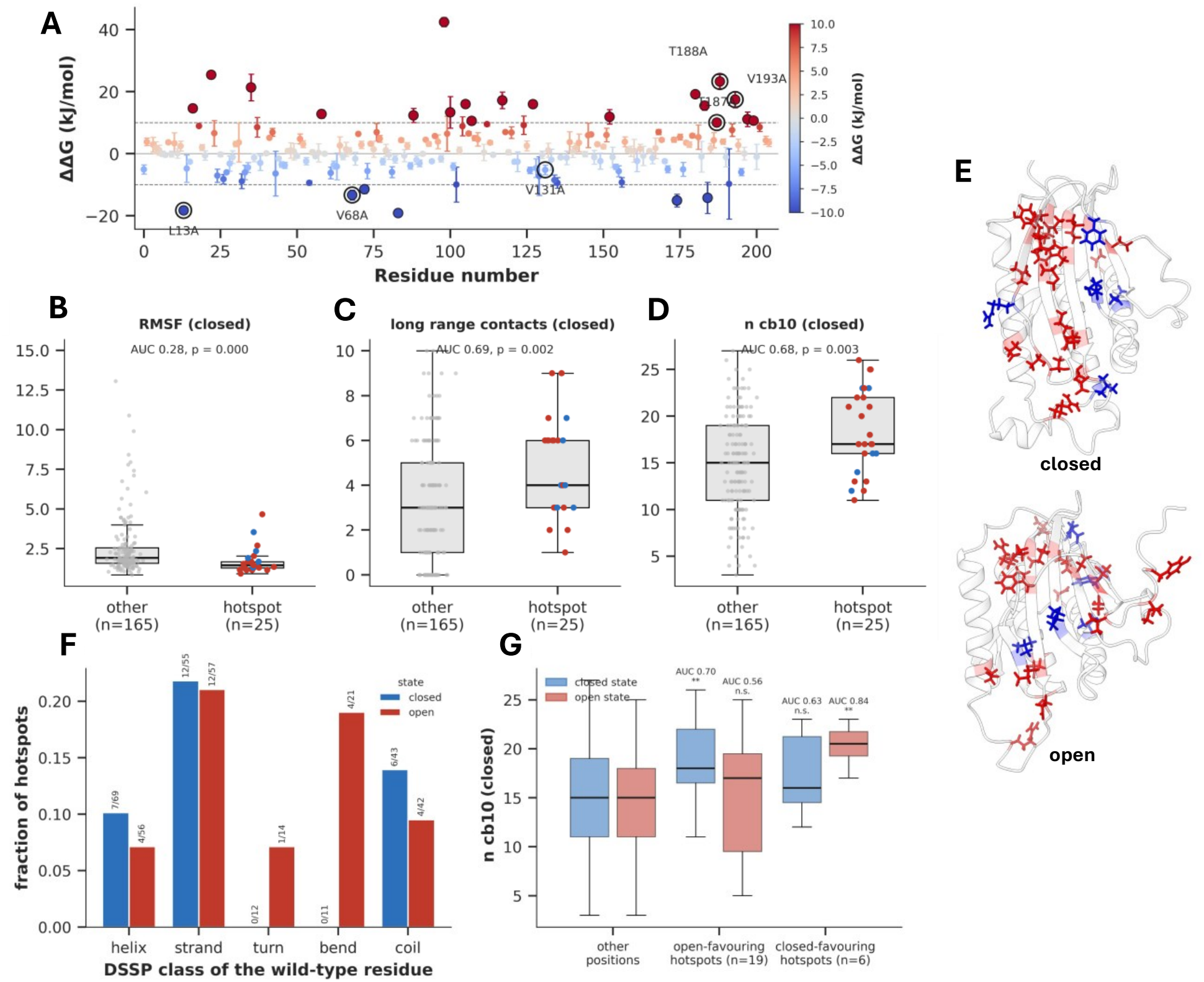
Structural determinants of large state-dependent mutation effects. (**A)** Alanine-scan ΔΔG per position (kJ/mol); positive values stabilize the open state, negative values the closed state. Dashed lines mark ±10 kJ/mol; the six experimentally tested mutants are circled and labeled. (**B-D)** Wild-type descriptors in the closed state (RMSF, long-range contacts, number of residues within 10 Å, n cb10) for hotspots versus all other positions. AUC is the probability that a hotspot has a higher value than another position; p, two-sided Mann-Whitney test. Hotspots are coloured by the direction of their effect (red, open; blue, closed). (**E)** Hotspots mapped onto the closed and open structures (same colours). (**F)** Fraction of positions in each DSSP class of the wild-type residue that are hotspots, in the closed and open state (numbers above the bars: hotspots/positions). **(G)** n cb10 in the closed and open state for open-favouring (n = 19) and closed-favouring (n = 6) hotspots compared with all other positions (AUC; ** and n.s. denote significant and not significant, respectively).

Hotspot residues are rigid and densely packed in the closed state (Fig 6B-D). Their wild-type RMSF is lower (median 1.44 vs. 1.94 Å; AUC 0.27, *p* < 0.001), and they have more long-range contacts (median 4 vs. 3; AUC 0.70, *p* = 0.001), more residues within 10 Å (17 vs. 15; AUC 0.69, *p* = 0.002). The same trends are present in the open state but weaker (AUC 0.63 for long-range contacts and for neighbors within 10 Å).

These associations are state-specific (Fig 6G). For the 19 hotspots that favor the open state, packing is higher in the closed state (residues within 10 Å: AUC 0.71, *p* = 0.004) but not in the open state (AUC 0.57, *p* = 0.37). Conversely, for the six hotspots that favor the closed state, packing is higher in the open state (AUC 0.85, *p* = 0.004; only six residues). Thus, a large |*ΔΔG*| arises where the mutated side chain contributes interactions specific to the state that the mutation destabilizes, as shown before.^17,29^

Hotspots are not limited to hydrophobic core residues: 12 of the 25 hotspots are charged (Asp, Glu, Lys or Arg), compared with 23 % of the other positions (*p* = 0.014), and 7 of 25 are exposed (RSA > 0.3 in the closed state). Even among the charged residues, hotspots have markedly more long-range contacts (median 3.5 vs. 1; AUC 0.82), suggesting that salt bridges and hydrogen-bond networks contribute in addition to hydrophobic packing.

Further trends (Fig 6F) were weaker and did not remain significant after multiple-testing correction: hotspots have more backbone hydrogen bonds (AUC 0.62), more aromatic neighbours (AUC 0.62) and are more often located in *β*-strands in the closed state (AUC 0.61; *p* = 0.03–0.05).

Since allostery plays a role in protein switches we tested whether hotspot residues show higher betweenness centrality, which would suggest a role in long-range communication. We found only a weak, non-significant trend (AUC 0.62, *p* =0.06), so our data do not indicate an allosteric role beyond local packing.

In summary, large state-dependent effects of alanine substitutions arise mainly where side chains are embedded in rigid, densely packed environments of one state. Low flexibility and a high number of contacts are the strongest signals, whereas contact order and backbone hydrogen bonding are weaker secondary indicators of structurally important positions.

## 7 Conclusion

Predicting mutations that alter the conformational equilibrium of metamorphic proteins remains challenging^2,3,16^ because their stability depends on the interplay of structural, energetic, and dynamic contributions in different conformational states. Here, we demonstrate that alchemical free-energy calculations provide a useful approach for identifying such mutations in MAD2.^18,19,30^ Importantly, the results suggest that conformational preference and the ability to undergo conformational switching are not necessarily opposing properties: mutations can strongly bias the preferred state while preserving the capacity to access the alternative conformation.

This distinction is particularly relevant for MAD2, whose function depends on regulated conversion between open and closed states.^4,6,9^ The ability of the tested mutants to interact with CDC20^35,36^ and to undergo TRIP13-mediated remodeling^12,13^ indicates that their conformational preferences are altered without abolishing the underlying switching mechanism. The different rates of CDC20 complex formation further suggest that mutations may influence not only the relative stability of the two states but also the kinetics of conformational conversion.^10,11^ However, the present experiments do not distinguish changes in equilibrium free energy from changes in transition barriers. Quantitative measurements of conformational populations and direct kinetic analyses will be required to resolve these contributions.

The comparison with machine-learning predictors highlights an important distinction between sequence–structure compatibility and conformational energetics. Inverse-folding models evaluate how well a sequence fits a given structural environment^24–27^, whereas the relative preference of two conformers depends on the energetic consequences of a mutation in both states. The limited agreement with the free-energy calculations therefore suggests that current structure-conditioned models do not fully capture the factors governing conformational bias. In particular, electrostatic contributions and changes in secondary-structure propensity may be difficult to infer from sequence-likelihood scores alone. Although combining different predictors modestly improved agreement with the simulations, these models are better considered as rapid prioritization tools than as replacements for physics-based free-energy calculations. Importantly, because the MD results serve as the reference in this comparison, the analysis evaluates agreement between computational approaches rather than their absolute accuracy against experiment.

The structural analysis suggests that conformational bias is frequently driven by the loss of interactions that are particularly important for stabilizing one of the two states. Mutations at rigid and densely packed positions are therefore more likely to produce substantial effects, especially when the local interaction environment differs between conformers. The contribution of charged residues further indicates that these effects cannot be explained by hydrophobic packing alone. Instead, local packing, electrostatics, hydrogen bonding, and secondary-structure preferences appear to contribute in combination.^19^ These observations provide a potential strategy for prioritizing candidate positions for conformational biasing without initially performing a complete mutation scan. Nevertheless, the moderate correlations observed indicate that structural descriptors should be regarded as selection criteria rather than reliable predictors on their own.

Despite pronounced differences in residue connectivity between the open and closed states, our network analysis did not identify a clear association between hotspot positions and high betweenness centrality. Thus, the present results are more consistent with local structural destabilization than with a general mechanism involving highly connected allosteric residues. This does not exclude long-range coupling during MAD2 metamorphosis^17,29^, which would require analyses of the transition process itself rather than simulations of the two conformational states independently.

Several limitations should be considered. The experimental validation was restricted to a small, computationally selected subset of alanine mutants, and the chromatographic assays primarily report predominant conformational states rather than quantitative equilibrium populations. Furthermore, the computational analysis considers the two conformations as separate structural basins and does not explicitly describe the transition pathway. The use of backbone restraints during alchemical calculations may also limit mutation-induced structural relaxation.^49^ Finally, the alanine scan does not capture the full diversity of possible amino acid substitutions or potential non-additive effects between mutations.^32^ Further experimental and computational studies will be required to assess these aspects and to determine how the predicted conformational biases affect MAD2 function in the cellular environment.

Together, this work provides a framework for investigating and engineering conformational preferences in metamorphic proteins.^3,16^ The combination of alchemical free-energy calculations with structural analysis can identify mutation sites that are difficult to recognize using sequence-based predictors alone. More broadly, the ability to tune conformational equilibria while retaining conformational flexibility offers opportunities to study the energetic principles underlying protein metamorphosis and to develop proteins with controlled, yet reversible, conformational preferences.^14,15^

## 8 Methods

### 8.1 Structure selection and system setup

Structures for the closed and open state were chosen from the x-ray structure pdb: 2v64^4^ (resolution 2.90 Å). Both termini of each subunit were capped with ACE and CT3 groups using CHARMM-GUI.^37^ System setup in CHARMM-GUI included solvating with TIP3P water, and adding 150 mM NaCl.^38,39^ All simulations used the CHARMM36m force field.^40^

### 8.2 System Equilibration and Simulation

Simulations were conducted with GROMACS 2025^41–44^ using the CHARMM36m force field^40^ and TIP3P water model^45^ at 310.5K. Energy minimization was carried out using the steepest descent algorithm until convergence. Short-range electrostatics and van der Waals interactions used a 1.2nm cutoff; long-range electrostatics were treated with PME.^46^ Force-switch (vdW) and potential-shift (Coulomb) modifiers ensured smooth transitions. Covalent bonds involving hydrogen were constrained with LINCS,^47^ using a 2 fs timestep.

Initial NVT equilibration used the Langevin thermostat (*τ* = 1 ps), followed by an NPT with Langevin thermostat and C-rescale barostat^48^ (*τ* = 1 ps, isotropic). Each system was run for 5 µs and 3 replicas (NPT) with the Langevin thermostat and C-rescale barostat (*τ* = 1 ps, isotropic).

### 8.3 Free energy calculations

For all free energy calculations from MD simulations pmx^19,20^ was used to introduce mutations, create hybrid structures and topologies following the protocol from Aldeghi et al.^18,49^

The mutated system was energy minimized by steepest descent and equilibrated for 500 ps at constant temperature (310.5K) and pressure (1 bar) using the Langevin thermostat^50^ and Berendsen barostat^51^ for temperature and pressure coupling. This was followed by a 50 ns equilibrium simulation run with Langevin thermostat and Parrinello-Rahman barostat^52^.

The last 20 ns of the equilibrium run were used to extract 200 start frames for the nonequilibrium transition reactions, with a spacing of 100 ps between each frame. The nonequilibrium simulations were run for 100 ps with Langevin thermostat for temperature and Parrinello-Rahman barostat for pressure coupling.

For all wt systems *λ* was set to 0, while for all mutant systems *λ* was set to 1. A cutoff of 1.0 nm and Particle-mesh Ewald^46^ was applied for the short range and long range interactions for the calculation of Coulomb and van der Waals potentials, respectively. For the alchemical transitions soft-core potentials were used for the non-bonded interactions.^53^ Covalent bonds involving hydrogen atoms were constrained with the LINCS algorithm^47^ (dt = 2 fs). To avoid partial unfolding for more unfavourable mutations position restraints were applied to all *C_α_* atoms of the protein backbone (*FC_x_*_,*y*,*z*_ = 1000 kJ mol⁻¹ nm⁻²) for all simulation steps.

We started with an alanine scan over the whole protein (190 mutants) to identify residues whose mutation clearly shifts the equilibrium between the two states. For each mutant, the statistical uncertainty was estimated as the standard deviation *s* of *ΔΔG* over three replicas (mean *s* = 1.8 kJ/mol, median 1.5 kJ/mol). Significance was assessed with a two-sided one-sample *t*-test of the replica mean against zero, *t* = |*ΔΔG*|/(*s*/√3) with two degrees of freedom.

### 8.4 Protein expression and purification

A list of all buffers and materials used in this study is found in the SI in Tables S3-11.

#### MAD2 ^WT^ and MAD2 point mutants

were expressed as fusion constructs with an N-terminal GST tag in *E. coli*. Pellets were resuspended in buffer B supplemented with 1 mM PMSF and 10 µg/50 mL DNase I. Resuspended cells were sonicated for 5 minutes (5 seconds on, 10 seconds off, at an amplitude of 30%). Lysate was solubilized by centrifugation (15,000 × g, 30 min, 4 °C). The supernatant was applied to glutathione agarose beads (3 mL) previously equilibrated with buffer B and incubated for 1 hour at 4 °C. Beads and sample were applied to a gravity-flow column and washed with 10 column volumes buffer B. The protein was eluted after proteolytic cleavage at the 3C site using PreScission protease (3 hrs, 4 °C). The eluate was concentrated with Amicon-Ultra-15 Centrifugal Filter 10 kDa MWCO (Millipore). For further purification with size exclusion chromatography, the sample was applied on a Superdex 200 Increase 10/300 GL column equilibrated with buffer B. The fractions corresponding to MAD2 peak (Fig S2) were pooled and concentrated with Amicon-Ultra-4 Centrifugal Filter 10 kDa MWCO. The purified protein was flash-frozen in liquid nitrogen and stored at -80 °C.

#### MAD2 ^LL^

was expressed as a fusion construct with an N-terminal 6×His tag in *E. coli*. Pellets were resuspended in buffer B supplemented with 1 mM PMSF, 10 µg/50 mL DNase I, and 5 mM Imidazole. Resuspended cells were sonicated for 5 minutes (5 seconds on, 10 seconds off, at an amplitude of 30%). Lysate was solubilized by centrifugation (15,000 × g for 30 min, 4 °C). The supernatant was filtered using a 0.45 µm filter and applied to a 5 mL HisTrap column on ÄKTA start system for affinity chromatography. The unbound lysate was washed with 30 column volumes buffer B supplemented with 5 mM Imidazole. The tagged protein was eluted on an Imidazole gradient from 5 mM to 250 mM. Size exclusion chromatography and storage of the protein was performed as described in the section above. The N-terminal 6 × His tag was cleaved at the 3C site using PreScission protease (3 hrs, 4 °C) before performing anion exchange chromatography.

#### CDC20^MIM^

(CDC20^111-138^) was expressed as a fusion construct with an N-terminal GST tag in *E. coli*. Pellets were resuspended in buffer B supplemented with 1 mM PMSF and 10 µg/50 mL DNase I. Resuspended cells were sonicated for 5 minutes (5 seconds on, 10 seconds off, at an amplitude of 30%). Lysate was solubilized by centrifugation (15,000 × g for 30 min, 4 °C). The supernatant was filtered using a 0.45 µm filter and applied to a 5 mL GSTrap column. The unbound lysate was washed with 20 column volumes buffer B, followed by elution with buffer B supplemented with 20 mM reduced glutathione. Peak fractions were concentrated with Amicon-Ultra-15 Centrifugal Filter 10 kDa MWCO (Millipore). Size exclusion chromatography was performed by applying the sample on a Superdex 75 Increase 10/300 GL column equilibrated with buffer B. The fractions corresponding to the retention volume of GST-CDC20^111-138^ (Fig S2A) were pooled and concentrated with Amicon-Ultra-4 Centrifugal Filter 10 kDa MWCO. Protein aliquots were flash-frozen in liquid nitrogen and stored at -80 °C.

#### p31^comet^

was expressed as a fusion construct with an N-terminal GST tag in Hi5 cells. Cell pellets were resuspended in buffer B supplemented with 1 mM PMSF and 10 µg/50 mL DNase I. The sonication was performed at an amplitude of 25%, with the same duration as described in the above sections. Lysate was solubilized by centrifugation (15,000 × g, 30 min, 4 °C). The supernatant was filtered using a 0.45 µm filter. The protein was purified by affinity chromatography using a 5 mL GSTrap column, buffer B as wash buffer and buffer B supplemented with 20 mM reduced glutathione as elution buffer. The eluted protein was concentrated with Amicon-Ultra-15 Centrifugal Filter 50 kDa MWCO (Millipore). The N-terminal GST tag was cleaved at the 3C site by PreScission protease (overnight, 4° C). Size exclusion chromatography was performed using a Superdex 75 Increase 10/300 GL column. The protein was stored as described in the section above.

#### TRIP13

was expressed as a fusion construct with an N-terminal 6×His-GFP tag in Hi5 cells. Cell pellets were resuspended in buffer A supplemented with 1 mM PMSF, 10 µg/50 mL DNase I, and 5 mM Imidazole. Resuspended cells were lysed using ultrasonic pulses (5 sec on, 10 sec off, 5 min total, amplitude of 25 %). Lysate was solubilized by centrifugation (15,000 × g, 30 min, 4 °C). The supernatant was filtered using a 0.45 µm filter and applied to the 5 mL HisTrap column on ÄKTA start system. The unbound lysate was washed with 30 column volumes buffer B supplemented with 5 mM Imidazole. The tagged protein was eluted on an Imidazole gradient from 5 mM to 250 mM. Peak fractions were concentrated with Amicon-Ultra-15 Centrifugal Filter 50 kDa MWCO (Millipore). The N-terminal 6×His-GFP tag was cleaved at the 3C site by incubating with PreScission protease (overnight, 4 °C). Size exclusion chromatography was performed using a Superdex 200 Increase 10/300 GL column and the protein was stored as described in the section above.

### 8.5 Anion Exchange Chromatography

Purified MAD2 proteins were subjected to anion exchange chromatography using a 6 mL RESOURCE Q column and a NaCl gradient from 60 mM to 300 mM over 10 column volumes. Around 500 µg protein was diluted in buffer C to match the starting NaCl concentration. Fractions were loaded on 12% SDS-PAGE gels and visualized with Coomassie Brilliant Blue (CBB) staining.

### 8.6 GST Pulldown Assays

GST pulldown experiments were performed with glutathione agarose using GST-CDC20^111-138^ as a bait. Beads were pre-equilibrated in buffer PD. For pulldown experiments with MAD2 and CDC20^111-138^, proteins were added at 1.67 µM and 3.33 µM, respectively. For disassembly assays, preformed MAD2-CDC20^111-138^ complex was added at 2 µM, together with p31^comet^ at 4 µM and TRIP13 at 18 µM. All proteins were incubated separately before being added to 15 µL glutathione agarose beads in a total binding reaction volume of 30 µL. For the disassembly assays, ATP or ATPγS at 2 mM were added to the reaction as the last step before starting the incubation. The reaction mixture was centrifuged (500 × g, 30 sec, 4 °C) and the supernatant was removed before washing two times with buffer PD (500 µL) and centrifuging (500 × g, 30 sec, 4 °C). The supernatant was removed, 4x SDS loading dye (5 µL) was added to the beads, and boiled for 5 minutes at 95 °C before running on a 4-15 % TGX stain-free gel.

### 8.7 Mass photometry

Mass photometry measurements of MAD2 proteins were obtained on a OneMP mass photometer (Refeyn Ltd, Oxford, UK). Data was acquired using the AcquireMP software (Refeyn Ltd. v2.3). First, silicon gasket wells were placed on top of a clean, dust-free coverslip. A drop of immersion oil was applied before placing a coverslip on the microscope stage. Buffer B (20 µL) was pipetted into one gasket well, and the focal point was selected and locked. Each sample was added into the well at 30 nM and data were acquired with an acquisition time varying between 60 seconds and 100 seconds. The timing was adjusted until a sufficient number of landing events was obtained while avoiding saturation. DiscoverMP software (Refeyn Ltd. v2.3) was used to analyze the data.

### 8.8 Stain-Free Protein Quantification

Stain-free quantification was performed using 4-15 % TGX stain-free gels (Bio-Rad). Purified proteins were loaded on the gels and separated by electrophoresis. The bands were visualised using the UV transilluminator Gel Doc EZ imager (Bio-Rad Laboratories). Intensities of protein bands were calculated using GelAnalyzer software (version 23.1, Istvan Lazar Jr., PhD) and normalized against the number of tryptophan residues of the selected protein. The results are shown as mean + standard deviation, calculated with GraphPad Prism (version 9.0.0).

### 8.9 Prediction of mutation bias via machine-learned predictors

We followed the protocol established by Cavanagh et al.,^16^ using the MD energy minimized structures of the closed and open conformation of MAD2 derived from PDB entry 2V64^4^ as reference structures. The sequence of the modeled chain was read from each structure (standard residues only; terminal caps were ignored). For all 206 positions, all 19 single-point substitutions were generated (3914 variants in total).

Each variant was scored on both structures with four structure-conditioned models: ProteinMPNN^24^ (v_48_020 weights, ColabDesign implementation; sum over all positions of the log-probability of the residue given the backbone and all other residues, i.e. a pseudo-log-likelihood), Frame2seq^27^ (average of the logits of the three ensemble models, sequence input fully masked, mean per-residue pseudo-log-likelihood), ESM-IF1^26^ (autoregressive log-likelihood of the full sequence given the backbone coordinates) and ThermoMPNN^28^ (predicted *ΔΔG* of the single mutation, sign inverted such that larger values indicate more stabilizing mutations). For ProteinMPNN, Frame2seq and ESM-IF1, the score of a variant *v* on structure *s* is the difference between its score and the score of the wild-type sequence, *S*^(*s*)^(*v*) = l^(*s*)^(*v*) − l^(*s*)^(wt), where l is the log-likelihood described above.

To make the scores of the two structures comparable, each score was standardized to zero mean and unit variance over all variants, *z*^(*s*)^(*v*). The bias of a variant towards the open state was defined as *B*(*v*) = *z*^(open)^(*v*) − *z*^(closed)^(*v*), so that positive values indicate stabilization of the open and negative values of the closed state (in units of standard deviations). An ensemble prediction was obtained by averaging the standardized scores of the four models for each state before taking the difference. Mutations are numbered according to their position in the modeled sequence.

For direct comparison with the MD-derived *ΔΔG*, the predicted scores were converted into units of free energy (kcal/mol). For the likelihood-based models, the score was interpreted as a Boltzmann-weighted favorability, *ΔG*^(*s*)^(*v*) = *RT S*^(*s*)^(*v*) with *T* = 310 K and the predicted bias towards the open state was defined as *ΔΔG*_ML_(*v*) = *ΔG*^(open)^(*v*) − *ΔG*^(closed)^(*v*), such that positive values indicate stabilization of the open and negative values of the closed state. For ThermoMPNN, which directly predicts stability changes in kcal/mol, the difference of the (sign-inverted) predictions between the two states was used. This conversion is a heuristic that assumes the likelihoods are proportional to Boltzmann weights; it does not affect rank correlations or the sign of the predicted bias.

## Supplementary Material

The supplementary material contains additional figures and tables complementing the data presented in the main text. Further it contains tables for materials used in the experiments and mentioned in the methods section.

## Acknowledgements

Funding from the Max Planck Society is gratefully acknowledged. AF additionally acknowledges funding by the Deutsche Forschungsgemeinschaft (DFG) / German Research Foundation (project number 542770124).

## Author Contributions

LS, AF, and BdG conceptualized the study. LS, MD, and SS conducted the investigation and performed the visualization. AF and BdG supervised the study. LS wrote the original draft. LS, MD, SS, AF, and BdG contributed to reviewing and editing the manuscript.

## Competing Interests

The authors declare no competing financial interests.

## Data and materials availability

Additional information can be found in the Supplementary Information. The computational data as well as MAD2 systems simulation starting structures for both conformations are publicly available at: https://doi.org/10.5281/zenodo.24687708.

## AI Disclosure Statement

Claude Opus 5.5 was used during writing of the manuscript for checking for grammar, formatting and overall consistency of the study.

## Notes

### Competing Interest Statement

The authors have declared no competing interest.

