## Supplemental Information for "Comparison of physics-based and machine-learned predictors for conformational biasing mutations in MAD2"

*Shared first author

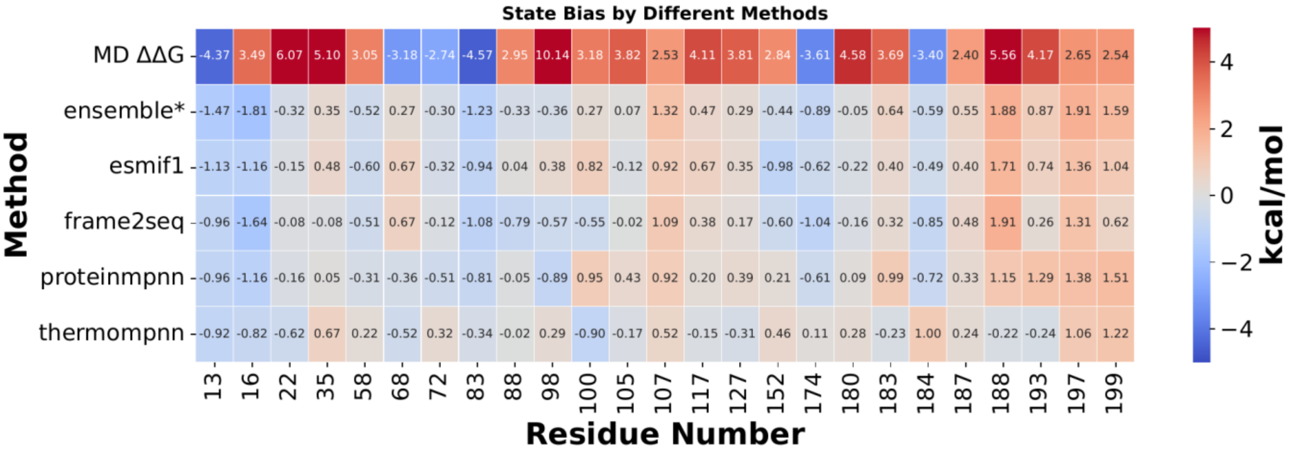

***Figure S1: Overview of the alanine mutations with an*** $|\Delta\Delta G| \geq 10$.

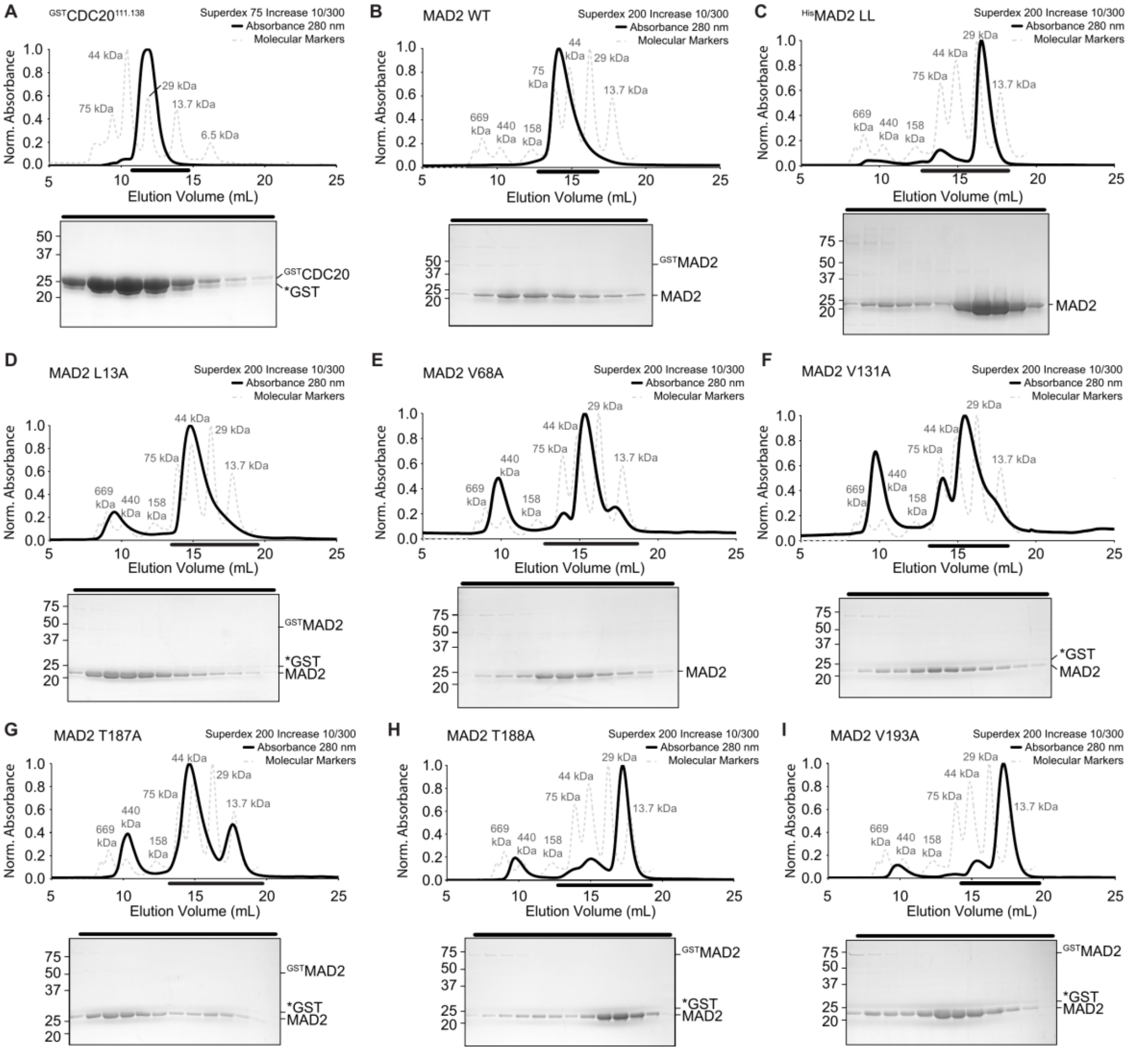

***Figure S2: Size exclusion chromatography of MAD2 variants. A-I:*** *SEC profiles of* $^{GST}CDC20^{111-138}$*,* $MAD2^{WT}$*,* $MAD2^{LL}$ *and six MAD2 point mutants after GST-affinity purification. MAD2 elutes in sizes corresponding to both monomers (25 kDa) and dimers.*

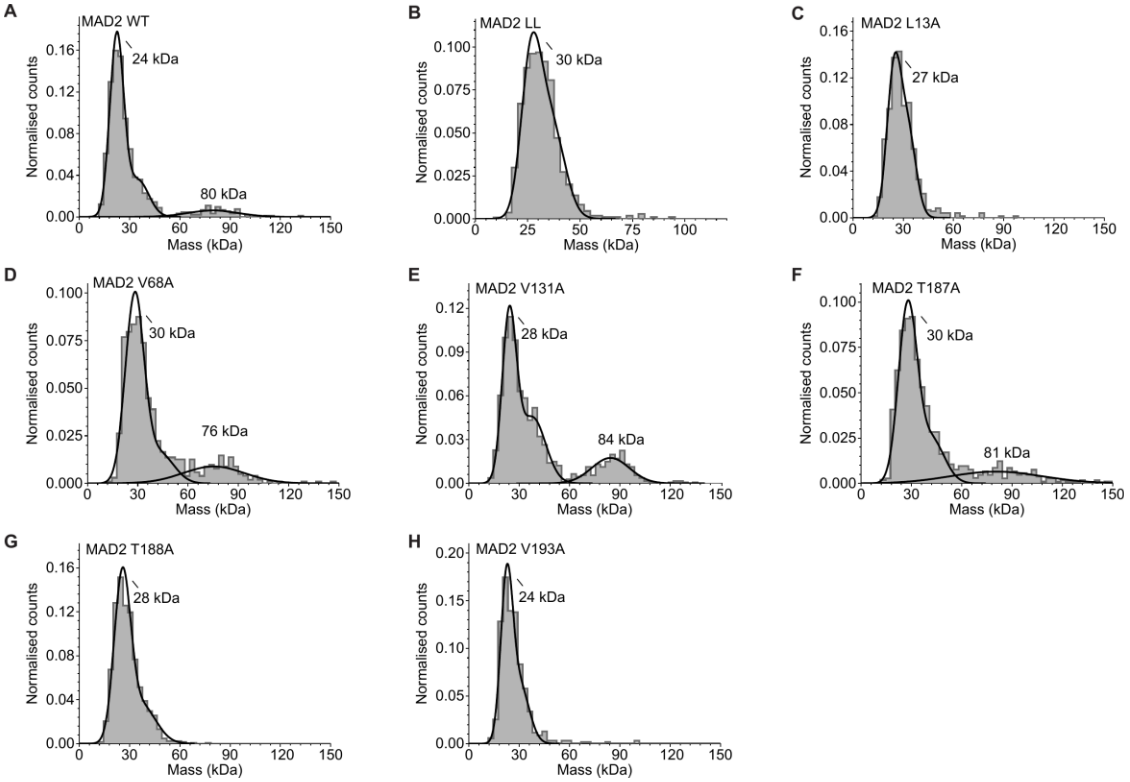

***Figure S3: Mass photometry measurements showing the oligomeric state of MAD2 variants at low concentrations.*** *Monomer size: 25 kDa. The experiment is performed at 30nM MAD2.*

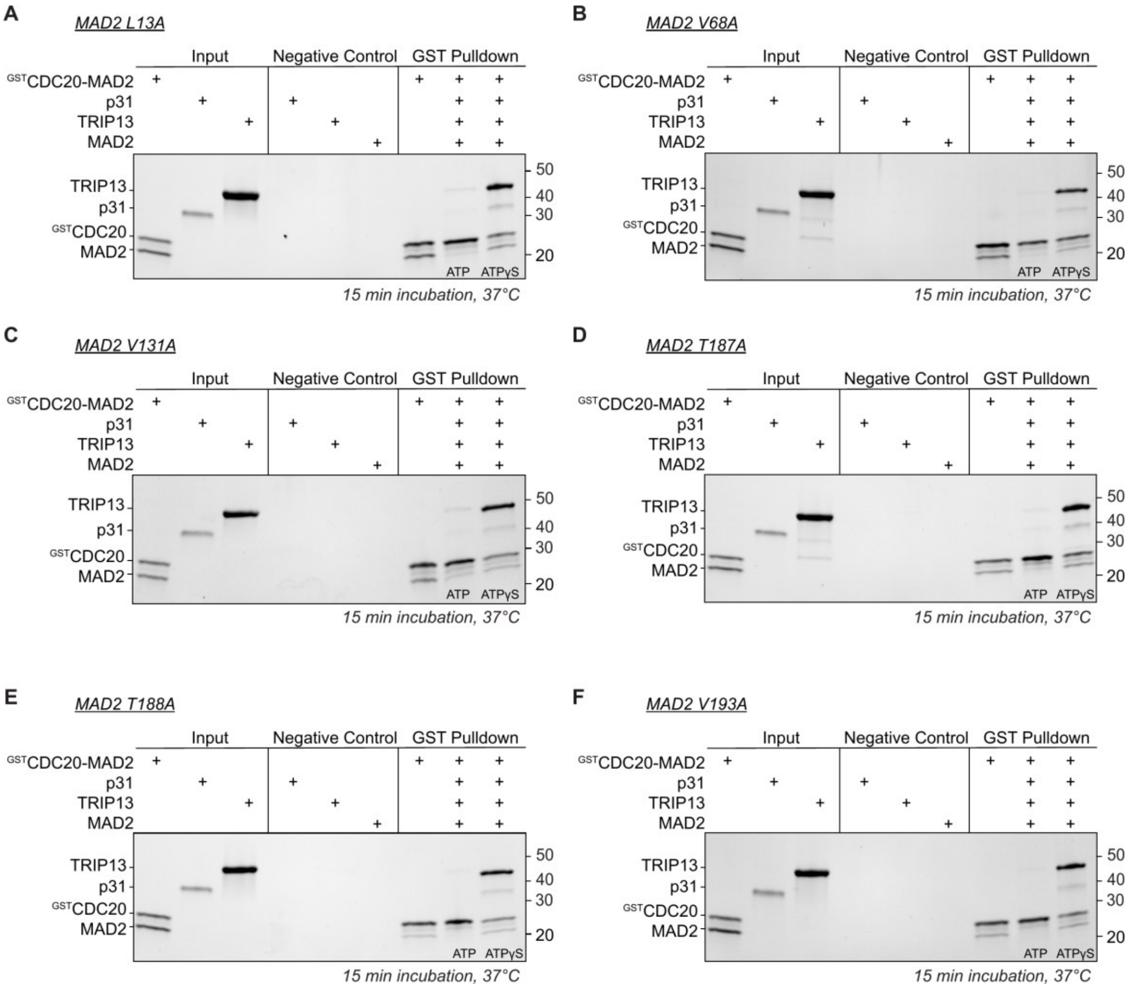

***Figure S4: MAD2 remodelling by TRIP13. (A-F)*** *Stainfree SDS-PAGE gels showing representative replicates of the pulldown-based TRIP13 remodeling experiments described in Figure 3. The preformed MAD2-CDC20 complex is disassembled by TRIP13 activity using its cofactor p31. All proteins were incubated at 37°C for 15 minutes.*

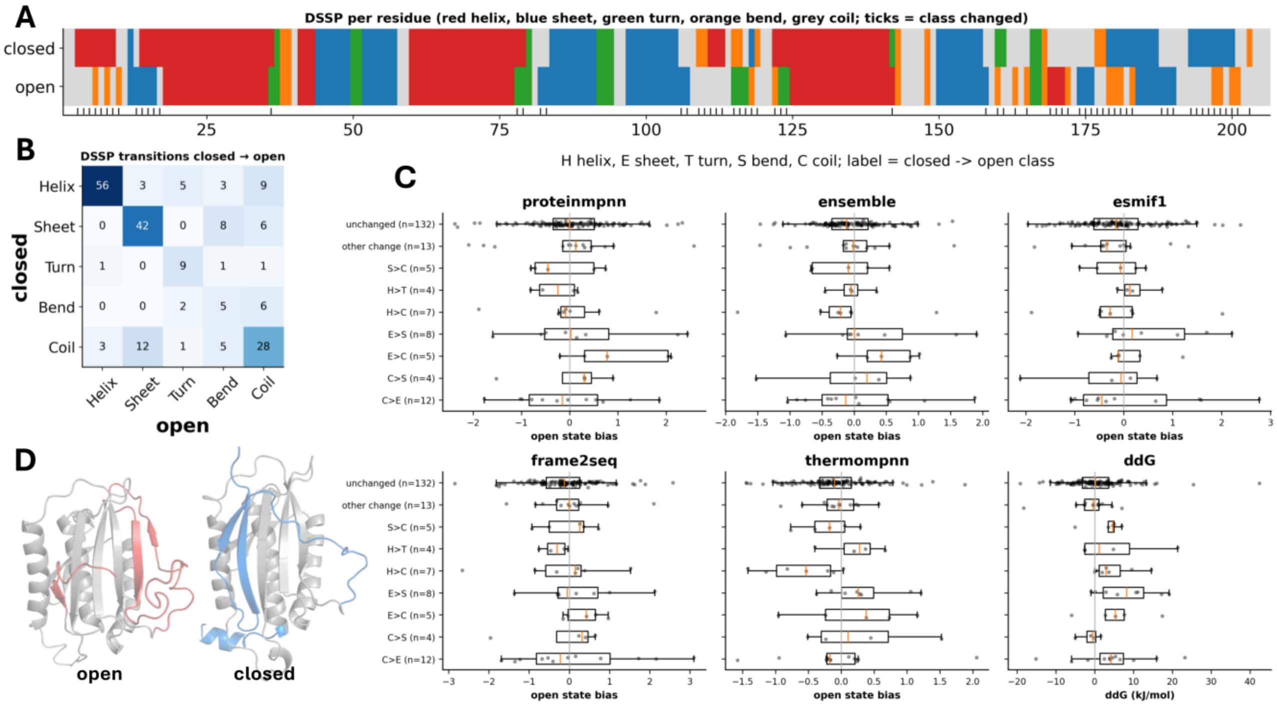

***Figure S5: Overview over different DSSP features.*** ***A*** *DSSP of both states.* ***B*** *DSSP transitions.* ***C*** *Predicted trends grouped by DSSP transition for each predictor.* ***D*** *Main structural changes in the structure for each state.*

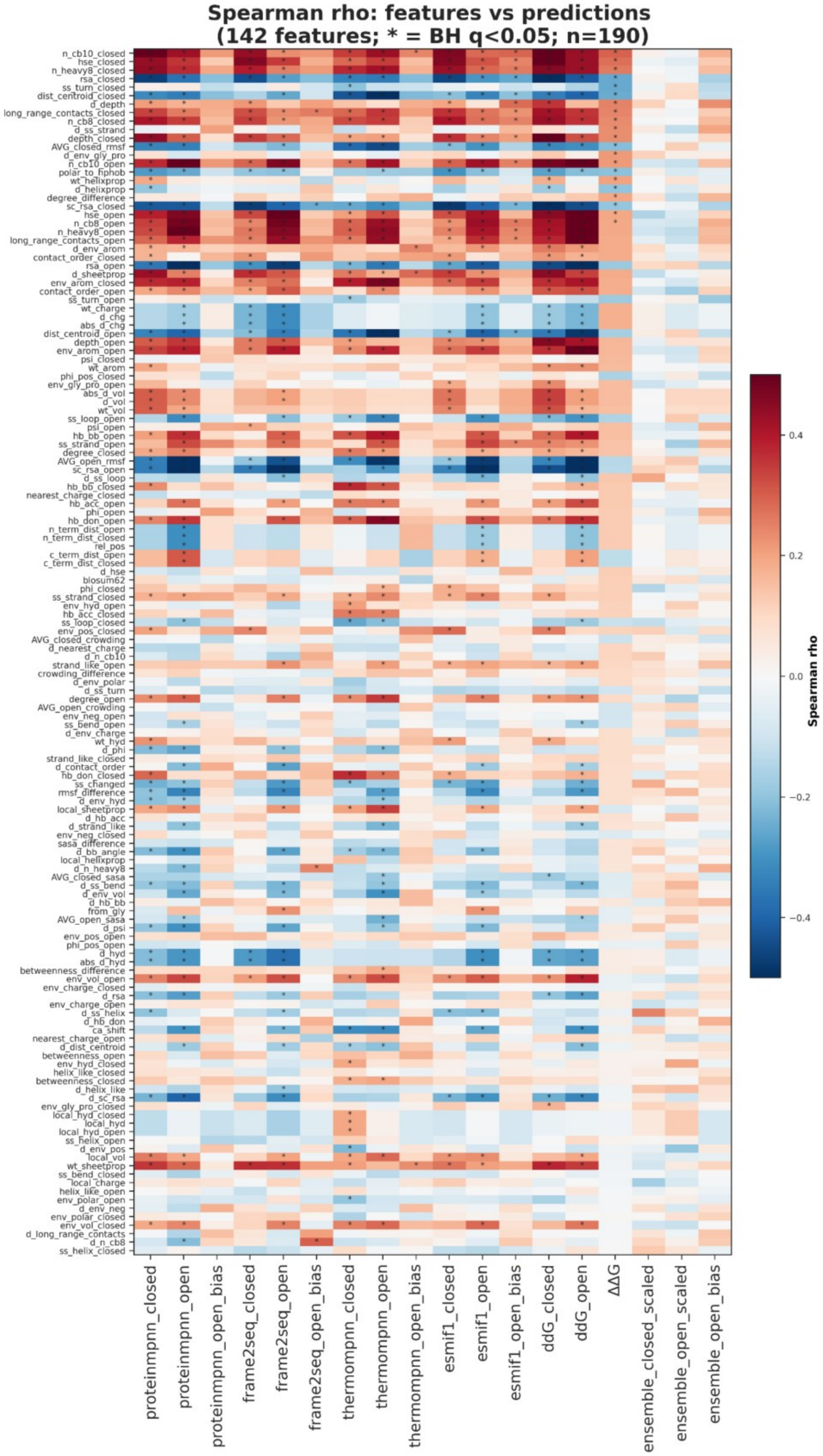

Spearman rho: features vs predictions
(142 features; * = BH q<0.05; n=190)
n_cb10_closed
hse_closed
n_heavy8_closed
rsa_closed
ss_turn_closed
dist_centroid_closed
d_depth
long_range_contacts_closed
n_cb8_closed
d_ss_strand
depth_closed
AVG_closed_rmsf
d_env_gly_pro
n_cb10_open
polar_to_hphob
wt_helixprop
d_helixprop
degree_difference
sc_rsa_closed
hse_open
n_cb8_open
n_heavy8_open
long_range_contacts_open
d_env_arom
contact_order_closed
rsa_open
d_sheetprop
env_arom_closed
contact_order_open
ss_turn_open
wt_charge
d_chg
abs_d_chg
dist_centroid_open
depth_open
env_arom_open
psi_closed
wt_arom
phi_pos_closed
env_gly_pro_open
abs_d_vol
d_vol
wt_vol
ss_loop_open
psi_open
hb_bb_open
ss_strand_open
degree_closed
AVG_open_rmsf
sc_rsa_open
d_ss_loop
hb_bb_closed
nearest_charge_closed
hb_acc_open
phi_open
hb_don_open
n_term_dist_open
n_term_dist_closed
rel_pos
c_term_dist_open
c_term_dist_closed
d_hse
blosum62
phi_closed
ss_strand_closed
env_hyd_open
hb_acc_closed
ss_loop_closed
env_pos_closed
AVG_closed_crowding
d_nearest_charge
d_n_cb10
strand_like_open
crowding_difference
d_env_polar
d_ss_turn
degree_open
AVG_open_crowding
env_neg_open
ss_bend_open
d_env_charge
wt_hyd
d_phi
strand_like_closed
d_contact_order
hb_don_closed
ss_changed
rmsf_difference
d_env_hyd
local_sheetprop
d_hb_acc
d_strand_like
env_neg_closed
sasa_difference
d_bb_angle
local_helixprop
d_n_heavy8
AVG_closed_sasa
d_ss_bend
d_env_vol
d_hb_bb
from_gly
AVG_open_sasa
d_psi
env_pos_open
phi_pos_open
d_hyd
abs_d_hyd
betweenness_difference
env_vol_open
env_charge_closed
d_rsa
env_charge_open
d_ss_helix
d_hb_don
ca_shift
nearest_charge_open
d_dist_centroid
betweenness_open
env_hyd_closed
helix_like_closed
betweenness_closed
d_helix_like
d_sc_rsa
env_gly_pro_closed
local_hyd_closed
local_hyd
local_hyd_open
ss_helix_open
d_env_pos
local_vol
wt_sheetprop
ss_bend_closed
local_charge
helix_like_open
env_polar_open
d_env_neg
env_polar_closed
env_vol_closed
d_long_range_contacts
d_n_cb8
ss_helix_closed
proteinmpnn_closed
proteinmpnn_open
proteinmpnn_open_bias
frame2seq_closed
frame2seq_open
frame2seq_open_bias
thermompnn_closed
thermompnn_open
thermompnn_open_bias
esmif1_closed
esmif1_open
esmif1_open_bias
ddG_closed
ddG_open
ΔΔG
ensemble_closed_scaled
ensemble_open_scaled
ensemble_open_bias
0.4
0.2
0.0
−0.2
−0.4
Spearman rho

***Figure S6: Overview over different all analyzed features for all predictors.*** *The bias and ddG columns show spearman correlations for the open vs closed shifts. Other columns show correlations to predicted stability shifts per state.*

| **Mutant** | **Species** | **Stabilized state** | **Functional interpretation** | **Primary publication** | **DOI/PMID** | **Notes** |
|---|---|---|---|---|---|---|
| ΔC (C-terminal deletion) | Human | Open (O-MAD2) | Inactive; cannot efficiently bind Cdc20 | Luo & Yu 2008 | PMID:19000814 | Deletion of C-terminal safety-belt region. |
| R133A | Human | Open + Closed equilibrium (monomeric) | Separates O- and C-MAD2 conformers; not conformation-locking | Luo et al. 2004 | PMID:15024386 | Disrupts dimerization and enabled isolation of both conformers. |
| L13A | Human | Closed (C-MAD2) | Active; favors symmetric C-C dimer | Yang et al. 2008 | PMID:18318601 | Most widely used constitutively active mutant. |
| W75A | Human | Closed (C-MAD2) | Closed but defective in ligand binding | Yang et al. 2008 | PMID:18318601 | Binding-site mutation. |
| L153A | Human | Closed (C-MAD2) | Closed; retains Cdc20 binding | Yang et al. 2008 | PMID:18318601 | C-state stabilizing. |
| Y156A | Human | Closed (C-MAD2) | Closed; reduced Cdc20 affinity | Yang et al. 2008 | PMID:18318601 | C-state stabilizing. |
| F186A | Human | Open (O-MAD2) | Inactive; cannot adopt stable C-state | Yang et al. 2008 | PMID:18318601 | Located in safety-belt. |
| T188A | Human | Open (O-MAD2) | Inactive | Yang et al. 2008 | PMID:18318601 | Safety-belt mutant. |
| H191A | Human | Open (O-MAD2) | Inactive | Yang et al. 2008 | PMID:18318601 | Safety-belt mutant. |
| V197A | Human | Open (O-MAD2) | Inactive | Yang et al. 2008 | PMID:18318601 | Safety-belt mutant. |
| Y199A | Human | Open (O-MAD2) | Inactive | Yang et al. 2008 | PMID:18318601 | Safety-belt mutant. |
| T12A | Human | None (both states) | No strong conformational bias | Yang et al. 2008 | PMID:18318601 | Control mutant. |
| L84A | Human | None (both states) | No strong conformational bias | Yang et al. 2008 | PMID:18318601 | |
| I88A | Human | None (both states) | No strong conformational bias | Yang et al. 2008 | PMID:18318601 | |
| F151A | Human | None (both states) | No strong conformational bias | Yang et al. 2008 | PMID:18318601 | |
| L154A | Human | None (both states) | No strong conformational bias | Yang et al. 2008 | PMID:18318601 | |
| D158A | Human | None (both states) | No strong conformational bias | Yang et al. 2008 | PMID:18318601 | |
| D160A | Human | None (both states) | No strong conformational bias | Yang et al. 2008 | PMID:18318601 | |

| | | | | | |
|---|---|---|---|---|---|
| V163A | Human | None (both states) | No strong conformational bias | Yang et al. 2008 | PMID:18318601 |
| P164A | Human | None (both states) | No strong conformational bias | Yang et al. 2008 | PMID:18318601 |
| W167A | Human | None (both states) | No strong conformational bias | Yang et al. 2008 | PMID:18318601 |
| S170A | Human | None (both states) | No strong conformational bias | Yang et al. 2008 | PMID:18318601 |
| E179A | Human | None (both states) | No strong conformational bias | Yang et al. 2008 | PMID:18318601 |
| V181A | Human | None (both states) | No strong conformational bias | Yang et al. 2008 | PMID:18318601 |
| T187A | Human | None (both states) | No strong conformational bias | Yang et al. 2008 | PMID:18318601 |
| K192A | Human | None (both states) | No strong conformational bias | Yang et al. 2008 | PMID:18318601 |
| K200A | Human | None (both states) | No strong conformational bias | Yang et al. 2008 | PMID:18318601 |

***Table S1: MAD2 mutant literature***

| **Metric** | **closed** | **open** | **Δ(open-closed)** |
| --- | --- | --- | --- |
| nodes | 206 | 206 | 0 |
| edges | 706 | 728 | 22 |
| density | 0.0338 | 0.0348 | 0.0011 |
| mean degree | 6.8878 | 7.1024 | 0.2146 |
| max degree | 13 | 14 | 1 |
| isolated nodes | 0 | 0 | 0 |
| n components | 1 | 1 | 0 |
| giant compound size | 205 | 205 | 0 |
| avg clustering | 0.5089 | 0.5224 | 0.0134 |
| transitivity | 0.4478 | 0.4519 | 0.0040 |
| assortativity | 0.5445 | 0.4933 | -0.0513 |
| avg path (hops, GC) | 5.2432 | 5.0958 | -0.1474 |
| avg path (weighted, GC) | 1.9951 | 1.5485 | -0.4466 |
| diameter (hops, GC) | 16 | 14 | -2 |
| mean edge corr | 0.7363 | 0.7804 | 0.0441 |
| n communities | 16 | 10 | -6 |
| modularity | 0.5296 | 0.5246 | -0.0050 |
| mean betweenness | 0.0319 | 0.0319 | 0 |

***Table S2 Network analysis comparison for closed and open state simulations***

| Buffer | Composition |
|---|---|
| A | 25 mM HEPES (pH 7.5), 150 mM NaCl, 5% Glycerol, 10 mM $MgCl_2$, 0.5 mM TCEP |
| B | 25 mM HEPES (pH 8), 300 mM NaCl, 5% Glycerol, 10 mM $MgCl_2$, 0.5 mM TCEP |
| C | 25 mM HEPES (pH 8), 5% Glycerol, 10 mM $MgCl_2$, 0.5 mM TCEP |
| PD | 25 mM HEPES (pH 8), 300 mM NaCl, 5% Glycerol, 10 mM $MgCl_2$, 0.5 mM TCEP, 0.01% Triton X-100 |

***Table S3: Purification Buffers***

| | | |
|---|---|---|
| *Bacterial strains* | | |
| **Rosetta2™** | Novagen | Cat#71402 |
| XL10-Gold® Ultracompetent Cells | Agilent | Cat#200314 |
| **NEB®5-alpha** | New England Biolabs | Cat#C2987H |
| DH10EMBacY™ | Geneva Biotech | Cat#10361012 |

***Table S4: Bacterial Strains***

| | | |
|---|---|---|
| *Cell lines* | | |
| Sf9 insect cells (*Spodoptera frugiperda*) | Invitrogen | Cat#10503433 |
| High Five insect cells (*Trichoplusia ni*) | Invitrogen | Cat#10747474 |

***Table S5: Cell lines***

| | | |
|---|---|---|
| *Culture media* | | |
| LB medium | BioChemica | Cat#23143289 |

| | | |
|---|---|---|
| LB-agar | Roth | Cat#X969.2 |
| ESF 921 medium | Expression Systems | Cat#96-001-01 |
| Sf-900 medium | Gibco | Cat#12658-019 |

***Table S6: Culture Media***

| | | |
|---|---|---|
| *Chemicals, peptides, and recombinant proteins* | | |
| Tris(2-carboxyethyl)phosphine (TCEP) | VWR Chemicals | Cat#51805-45-9 |
| Triton X-100 | Merck | Cat#9036-19-5 |
| SERVA FastLoad 1 kb DNA Ladder | SERVA | Cat#39317.01 |
| SERVA Fastload 100 bp DNA Ladder | SERVA | Cat#39316.01 |
| SERVA DNA Stain G | SERVA | Cat#39803 |
| Protein Dual Color Standards | BioRad | Cat#1610374 |
| PageRuler™ Unstained Protein Ladder | Thermo Fisher Scientific | Cat#26614 |
| Gel Loading Dye, Purple (6X) | New England Biolabs | Cat#B7024S |

| | | |
| --- | --- | --- |
| X-TREMEGENE 9 DNA Transfection | Merck | Cat#6365779001 |
| 4-15% Mini-PROTEAN® TGX Stain-Free™ Protein Gels | BioRad | Cat#4568084 |
| 0.45 µm Syringe Filter | AMSTAT | Cat#C0000629 |
| Amicon® Ultra-15 concentrator 50 kDa | Millipore | Cat#UFC905024 |
| Amicon® Ultra-15 concentrator 10 kDa | Millipore | Cat#UFC901024 |
| T5 exonuclease | Epicentre | Cat#T5E4111K |
| Phusion® High-Fidelity DNA Polymerase | New England Biolabs | Cat#M0530 |
| Q5® High-Fidelity DNA Polymerase | New England Biolabs | Cat#M0491 |
| Taq DNA Polymerase | New England Biolabs | Cat#M0267 |
| Taq DNA Ligase | New England Biolabs | Cat#M0208 |
| DpnI | New England Biolabs | Cat#R0176S |
| Calcium Chloride | Roth | Cat#275P.1 |
| IPTG | Roth | Cat#2316.5 |

| | | |
|---|---|---|
| Pierce™ Glutathione Agarose | Thermo Fisher Scientific | Cat#16101 |

***Table S7: Chemicals and Enzymes***

| ***Recombinant DNA*** | | |
|---|---|---|
| pColi-GST-MAD2 | This study | N/A |
| pColi-GST-MAD2-L13A | This study | N/A |
| pColi-GST-MAD2-V68A | This study | N/A |
| pColi-GST-MAD2-V131A | This study | N/A |
| pColi-GST-MAD2-T187A | This study | N/A |
| pColi-GST-MAD2-T188A | This study | N/A |
| pColi-GST-MAD2-V193A | This study | N/A |
| pColi-6x-His-MAD2-LL | This study | Mapelli, M. M., 2007 |
| pColi-GST-CDC20$^{111\text{-}138}$ | This study | De Antoni et al., 2005 |
| pLIB-GST-p31$^{\textbf{comet}}$ | This study | N/A |

| | | |
|---|---|---|
| pLIB-6x-His-GFP-TRIP13 | This study | N/A |

***Table S8: Recombinant DNA***

| ***Commercial assay kits*** | | |
|---|---|---|
| QIAprep Spin Miniprep Kit | Qiagen | Cat#27106 |
| Plasmid Midiprep Kit | Invitrogen | Cat#K210015 |
| QIAquick PCR Purification Kit | Qiagen | Cat#28106 |

***Table S9: Kits***

| ***Columns and resins*** | | |
|---|---|---|
| GSTrap™ HP (1 mL; 5 mL) | Cytiva | Cat#17528101; Cat#17528201 |
| HisTrap™ HP (1 mL; 5 mL) | Cytiva | Cat#17524801; Cat#29051021 |
| Superdex 75 Increase 10/300 GL | Cytiva | Cat#29148721 |

| | | |
| --- | --- | --- |
| Superdex 200 Increase 10/300 GL | Cytiva | Cat#28990944 |
| RESOURCE Q, 6 ml | Cytiva | Cat#17117901 |

***Table S10: Columns and Resins***

| ***Software and algorithms*** | | |
| --- | --- | --- |
| Adobe Creative Cloud | Adobe Inc. | 5.8.0.592 |
| Graphpad PRISM | GraphPad Software Inc. | 9.0.0 |
| Snapgene | GSL Biotech | 5.3.2 |
| GelAnalyzer | Dr. Istvan Lazar Jr., PhD | 23.1 |
| PyMOL | Schrödinger, LLC | 2.5.0 |
| Microsoft® Office | Microsoft Corporation | 16.64 |

***Table S11: Software***
